# Expanding the *RHT1* allelic series provides tailored dwarfing variation for wheat improvement

**DOI:** 10.64898/2026.12.09.772550

**Authors:** Stephen G. Thomas, Megan Rafter, Rocío Alarcón-Reverte, Abdul Kader Alabdullah, Damiano Martignago, Matthew J. Campbell, Jackie Freeman, Archana Patil, Alison K. Huttly, Andrew L. Phillips, Sarah Collier, Michelle Leverington-Waite, Rajani Awal, Caroline Sparks, David Steele, March Castle, Andrew Riche, Malcolm J. Hawkesford, Atish Bansod, Rahul Bhosale, Teri-Louise North, Andrew Mead, Simon Griffiths, Peter Hedden, Stephen Pearce

## Abstract

The Green Revolution semi-dwarfing alleles *Rht-B1b* and *Rht-D1b* are widely deployed in modern wheat breeding, but their pleiotropic effects and limited flexibility in controlling plant height highlight the value of alternative dwarfing variants.

In the current study, we expanded the *RHT1* allelic series through the identification, development and characterisation of natural, chemically induced and genome-edited variants. We identified previously unexploited amino acid substitutions and premature stop codons affecting the N-terminal DELLA domain and distinct regions of the C-terminal GRAS domain across all three *RHT1* homoeologues, producing a broad range of plant height phenotypes. We demonstrated the feasibility of using targeted base editing to complement chemical mutagenesis and further expand functional variation at the *RHT1* loci.

To evaluate their breeding potential, we introgressed ten alternative *Rht-D1* alleles into four elite wheat backgrounds, revealing variation in plant height and agronomic performance between alleles and genetic backgrounds, providing a basis for selecting alternative dwarfing variants.

Together, these materials provide a diverse, genetically defined resource for investigating DELLA-mediated growth regulation and expanding the range of dwarfing alleles available for wheat improvement.

## Introduction

DELLA proteins are master regulators of plant growth and development, controlling processes such as stem elongation, seed germination, flowering time, and responses to biotic and abiotic stresses (Castro-Camba et al., 2022). They function as regulatory hubs by modulating transcriptional activity through protein-protein interactions with transcription factors from multiple families (Briones-Moreno et al., 2023). These interactions are predominantly mediated by the C-terminal GRAS domain, which contains conserved Leu Heptad Repeat 1 (LHR1), VHIID, LHR2, PFYRE, and SAW subdomains (Alabadí and Sun, 2025; Dahal et al., 2025; Islam et al., 2025; Xue et al., 2026). The N-terminal DELLA domain regulates sensitivity to gibberellin (GA), which promotes DELLA interaction with the GIBBERELLIN INSENSITIVE DWARF1 (GID1) receptor, leading to recruitment of the SKP1-CULLIN-F-box (SCF)^GID2^ ubiquitin E3 ligase complex and subsequent degradation by the 26S proteasome (Ueguchi-Tanaka et al., 2005; Davière and Achard, 2013). GA therefore regulates growth and development by controlling DELLA abundance.

Mutations in different DELLA protein regions have contrasting effects on DELLA activity and plant phenotype. Mutations affecting the N-terminal DELLA, LExLE and TVHYNP motifs can impair GA-mediated degradation, increasing DELLA stability and conferring dwarfism (Dill et al., 2004; Muangprom et al., 2005; Cassani et al., 2009; Pearce et al., 2011; Xue et al., 2026). By contrast, amino acid substitutions or truncations affecting the C-terminal GRAS domain can impair growth repression and produce a spindly, over-elongated phenotype (Ikeda et al., 2001; Chandler et al., 2002; Ugrin et al., 2023; Sokolowska et al., 2026). Allelic variation affecting these different regions can therefore be applied to characterise DELLA function and to generate a range of growth and developmental phenotypes.

In bread wheat (*Triticum aestivum* L.), DELLA proteins are encoded by three *REDUCED HEIGHT 1* (*RHT1*) homoeologues, *RHT-A1*, *RHT-B1*, and *RHT-D1* (Peng et al., 1999). The Green Revolution semi-dwarfing alleles *Rht-B1b* and *Rht-D1b* carry premature stop codons near the DELLA subdomain, with translational reinitiation at a downstream AUG codon producing an N-terminally truncated protein with reduced sensitivity to GA-mediated degradation (Peng et al., 1999; Van De Velde et al., 2021). These alleles have been widely deployed in modern wheat breeding, contributing to increased yield potential through improved lodging resistance and assimilate partitioning (Hedden, 2003). However, their effects on early vigour and other developmental traits, as well as the limited range of dwarfing phenotypes they confer, highlight the value of expanding *RHT1* diversity (Jatayev et al., 2020). The widespread use of plant growth regulators in some intensive production systems further shows the potential value of greater flexibility for the genetic control of plant height (Chantry et al., 2025).

Previous studies have identified additional natural and induced *RHT1* variants with different effects on plant height. These include the severe dwarfing alleles *Rht-B1c*, which contains an in-frame insertion in the DELLA domain, and *Rht-D1c*, which has additional copies of *Rht-D1b* (Pearce et al., 2011). The semi-dwarf *Rht-B1e* and *Rht-B1p* alleles carry premature stop codons in similar positions to *Rht-B1b* but are largely absent from modern germplasm (Pearce et al., 2011; Bazhenov et al., 2015). Although *Rht-A1* alleles are also not widely used in breeding, amino acid substitutions in the DELLA and LExLE subdomains of this protein can also reduce height (Li et al., 2013; Xie et al., 2024; Chen et al., 2026; Hale et al., 2026). Chemical mutagenesis has also identified amino acid substitutions in conserved GRAS subdomains that modify the effects of established dwarfing alleles, indicating that combined variation in DELLA and GRAS domains could confer intermediate height (Chandler and Harding, 2013; Mo et al., 2018).

In the current study, we describe the development and characterisation of an expanded *RHT1* allelic series including natural, chemically induced and genome-edited variants. By screening diverse germplasm and mutant collections, we identified previously unexploited amino acid substitutions and premature stop codons affecting different regions of all three *RHT1* homoeologues. We demonstrated the feasibility of targeted base editing of the conserved PFYRE subdomain and evaluated ten *Rht-D1* alleles introgressed into four elite UK wheat backgrounds in field conditions. Together, this broad collection of alleles affecting different regions of all three *RHT1* homoeologues provides a valuable resource to characterise DELLA function in plant growth and development and to expand the genetic variation available for wheat improvement.

## Materials and methods

### Plant materials and genotyping

The *Rht-A1i, Rht-D1i* and *Rht-D1j* alleles were identified in the sequenced Cadenza wheat TILLING population (Krasileva et al., 2017). M_4_ lines were obtained from the Germplasm Resource Unit, John Innes Centre, UK, and backcrossed to wild-type Cadenza to reduce background mutations. Two backcrosses were performed for *Rht-A1i, Rht-D1i* and *Rht-D1b* and one backcross was performed for *Rht-D1j* to reduce the number of background EMS-mutations.

Candidate mutations were confirmed by homoeologue-specific PCR using primers listed in Table S1. Genomic DNA was extracted from seedling tissue using a CTAB-based method and PCR was performed using HotShot Diamond PCR Mastermix 2X (Clent Life Science, HS002-10), using forward and reverse primers at a final concentration of 0.2 μM and with standard reaction conditions. PCR amplicons were purified using ExoSAP-IT Express (Applied Biosystems, MA, USA) and Sanger sequenced by Genewiz (Essex, UK).

PACE assays were developed for *Rht-D1i* and *Rht-D1j* to facilitate subsequent genotyping (Table S2). PACE assays for *Rht-B1b* and *Rht-D1b* were described previously (Rasheed et al., 2016). Reactions were performed using PACE® 2X Genotyping Master Mix (3CR Bioscience, Harlow, Essex, UK), with each allele-specific primer, labelled with HEX or FAM tails, at a final concentration of 0.17 μM and the common primer at 0.42 μM (Table S2). Reactions were run on a QuantStudio 1 real-time PCR system (ThermoFisher, MA, USA) using a two-stage PCR programme consisting of 10 cycles of 94°C/61°C and 26 cycles of 94°C/55°C.

Grains harvested from glasshouse-grown plants of *Rht-A1i* (BC_2_F_3_), *Rht-D1i* (BC_2_F_3_) and *Rht-D1j* (BC_1_F_3_) genotypes were used for EMS mutagenesis. Grains of each line were fully submerged in EMS solution (0.6% (v/v) EMS in dH_2_O for *Rht-A1i* and *Rht-D1i*, 0.4% (v/v) in dH_2_O for *Rht-D1j*) and incubated for 16 h at room temperature in a fume hood. Grains were then washed extensively with running water for 2-3 h, air dried in a fume hood and stored at 4 °C for 4 d prior to sowing. For *Rht-A1i*, mutagenised grain was sown in both field (1,500 M_1_ plants) and glasshouse (3,000 M_1_ plants) as pools of 300-400 individuals. The grain harvested from these plants was divided into two experimental blocks comprising field-derived and glasshouse-derived seed. Each block was sown in the field in 9 × 1.8 m plots with a density of ∼100 seeds/m^2^ corresponding to ∼1,680 M_2_ grains per plot, with three randomised replicates. Screens in *Rht-D1i* and *Rht-D1j* were performed similarly, using approximately 2,000 and 13,000 established M_1_ plants following low germination rates of EMS-treated grains (∼25%). For the *Rht-D1j* screen, approximately 468,000 M_2_ grains were harvested and sown in the field, corresponding to an average of 36 M_2_ grains per established M_1_ plant. Overgrowth mutants were identified visually across all plots.

Selected *Rht-A1* and *Rht-D1* alleles were backcrossed to the spring wheats Cadenza and Paragon (*Rht-B1a, Rht-D1a*) and the winter wheats Gleam, Freiston and Silverstone (*Rht-B1a, Rht-D1b*). Three independent backcross streams were maintained for each cross to minimise the effect of residual EMS-mutations and background variation. Selections at each backcross generation were made using PACE assays for *Rht-D1i* and *Rht-D1j* (Table S2) and Sanger sequencing for *Rht-A1a* (Table S1). Following three rounds of backcrossing (two for mutations in the Cadenza background), heterozygous plants were selfed and the resulting seed screened to identify lines homozygous for either the introduced allele or the parental allele (null segregants).

### Field experiments

All field experiments were grown at Rothamsted Research Experimental Farm in southeast England using standard farm practice for fertiliser and pesticide application, except where stated.

Landraces from the Watkins collection were evaluated in three field seasons (2021/2022, 2022/2023, and 2024/2025) using an experimental design described previously (Phillips et al., 2025). Each line was sown as 1 m^2^ plots at 300 seeds m^−2^ with a reduced rate of nitrogen fertiliser (80 kg N ha^−1^) and plant growth regulators to reduce lodging risk. Each trial was sown in the preceding autumn and harvested in the summer of the corresponding year. The trials were designed to allow for spatial variation, including three replicates of each accession distributed across the trial area. Plant height was measured on one representative stem from the center of each plot, from ground level to the top of the spike, excluding awns. For lodged plants, the full stem length was measured.

*Rht-D1i, Rht-D1j* and *Rht-A1i* alleles were evaluated in three field seasons (2015/2016, 2016/2017, and 2018/2019). In 2015/2016, field-grown BC_2_F_5_ seed of genotypes *Rht-D1b, Rht-A1i* and *Rht-D1i* lines were grown. For *Rht-D1j* the generation was BC_1_F_4_. Subsequent years used seed derived from these lines grown in the field. Each experiment was sown as 9 × 1.8 m plots sown in a randomised complete block design consisting of four biological replicates and included wild-type Cadenza, *Rht-D1b* and *ga20ox1* genotypes as controls.

Heading date was recorded when approximately 50% of the ears on the primary tillers completely emerged from the flag leaf sheath. Plot height was measured at ten positions within each plot using a floating polystyrene disc on a graduated staff. Grain yield was calculated at 85% dry weight from the harvested 9 × 1.5 m central part of each plot. Hagberg falling number was calculated from combine-harvested grain which was dried at 30 °C for 7 d and milled using a ZM200 Ultra Centrifuge Mill (Retsch, Haan, Germany). Milled flour samples (2-4 g) were used to calculate moisture content using a minispec NMR (Bruker, MA, USA). Falling number values were calculated using a Falling Number 1000 (Perten, Sweden) according to the manufacturer’s instructions. To measure individual yield components, one hundred tillers were harvested by hand from the centre of each plot, cutting as close to soil level as possible. Samples were dried in a glasshouse for one week after harvest. Using ten tillers selected at random from each plot, spike length was measured from the base of the last spikelet to the tip of the terminal spikelet (excluding awns) and spikelet number was calculated, excluding undeveloped basal spikelets. Total stem length and individual internode lengths were measured from ten of these tillers. Grain number per spike was calculated from 25 spikes of each genotype and organised by spikelet to calculate positional differences. Following threshing, grain and straw were separated, dried at 105 °C for 16 h and weighed to calculate thousand grain weight (TGW) and harvest index values. Grain area, width and length was measured from samples of ∼200 grains using a MARViN-Digital Seed Analyser (MARViTECH GmbH, Germany).

Phenotypic data were analysed separately for each experiment and trait by fitting a linear model with genotype and replicate block as fixed effects matching the randomised complete block design. Each row of 32 plots cut across all 4 replicate blocks, as a long-row blocking structure, also contains a complete replicate of the 32 lines. Estimated marginal means and standard errors were calculated for each genotype and the genotype, long-row and row-by-column random effects were analysed using Type III ANOVA. Fisher’s LSD at the 5% level was calculated from pairwise comparisons between genotypes. Model assumptions were assessed using residual plots, Shapiro-Wilk tests of residual normality and Levene’s tests for homogeneity of variance among genotypes.

Selected *Rht-A1i*, *Rht-D1i* and *Rht-D1j* intragenic mutants were evaluated for two years in the Cadenza genetic background in 2020/2021 and 2022/2023 using BC_2_F_5_ lines of each genotype as 9 × 1.8 m plots. Other genotypes were included in the experiment but are not reported here. Field experiments were arranged in a resolvable row-column design with four replicate blocks to account for spatial variation. Each row of 32 plots cut across all four replicate blocks as part of the long-row blocking structure. Phenotypes were analysed for each year separately using a linear mixed model including genotype as a fixed effect and using replicate block, row-within-replicate, column-within-replicate and long-column effects as random effects. Models were fitted by restricted maximum likelihood and the effect of genotype on each trait tested using analysis of variance with denominator degrees of freedom estimated from the mixed model. Estimated marginal means and standard errors were calculated for each genotype. Pairwise genotype comparisons were summarised using least significant difference values at the 5% significance level. Models were assessed using residual plots, Shapiro-Wilk tests of residual normality and Levene’s tests for homogeneity of variance among genotypes.

Ten alternative *Rht-D1* alleles were evaluated in Gleam, Freiston, Paragon and Silverstone backgrounds in field trials grown in 2023/2024 and 2024/2025, alongside a number of other winter wheat accessions. In 2025/2026, seven and five alternative alleles were tested in the Freiston and Silverstone backgrounds, respectively. In the 2023/2024 trial, a corresponding null segregant was included for each allele-background combination, whereas in the 2024/2025 and 2025/2026 trials, a single parental control genotype was included for each varietal background. In all years, the trials had an underlying row-column blocking structure within replicate blocks to allow for spatial heterogeneity, also incorporating components (long columns, long column groups) across the replicate blocks to capture the potential effects of farm management operations. The 2023/2024 trial structure comprised three replicate blocks each of 13 rows × 20 columns, with 10 long-column groups each of 2 columns and 39 rows, the 2024/2025 trial structure comprised three replicate blocks each of 7 rows × 20 columns, with 10 long-column groups each of 2 columns and 21 rows and the 2025/26 trial structure comprised three replicate blocks each of 10 rows × 27 columns. Plots measured 3.5 m × 1.8 m and were sown at 350 seeds m^−2^. Nitrogen fertilizer was applied in three spring applications. In 2024, these were 192 kg ha^−1^ Sulphur N, supplying 50 kg N ha^−1^, on 20^th^ March; 290 kg ha^−1^ Nitram, supplying 100 kg N ha^−1^, on 24^th^ April; and 145 kg ha^−1^ Nitram, supplying 50 kg N ha^−1^, on 15^th^ May. In 2025, the equivalent applications were made on 5^th^ March, 29^th^ April and 22^nd^ May, with the final Nitram application increased to 203 kg ha^−1^, supplying 70 kg N ha^−1^. In 2026, 50 kg N ha^−1^ Nitram was applied 19^th^ March, 16 kg N ha^−1^ as sulphate of ammonia was applied 9^th^ April, 84 kg N ha^−1^ Nitram was applied 20^th^ April and 50 kg N ha^−1^ Nitram was applied 6^th^ May. Plots affected by establishment or management issues, including low seed rate, were classified as missing before statistical analysis.

Plant height was measured from ground level to the top of the spike, excluding awns. Mean values were calculated from five representative central stems per plot in 2023/2024 and three representative central stems per plot in 2024/2025 and 2025/2026. Heading date was measured as days to GS61 in 2023/2024 and 2025/2026 (first anthers visible, transformed to days since 1^st^ May) and days to GS65 in 2024/2025 (50% of anthers mature, transformed to days since 1^st^ May). Grain yield was calculated from the total grain fresh weight per plot, measured by onboard weighing on a plot combine harvester. A grain subsample was dried at 105 °C for 16 h to determine moisture content and plot grain weight adjusted to 85% dry matter before calculating yield from plot weight and area. Specific weight was recorded on the combine harvester. Results of this trait should be interpreted with caution since model diagnostics indicated non-normal residuals and an apparent upper bound in fitted values. Thousand grain weight was measured using a Marvitech seed analyser from approximately 1000 oven-dried grains, and grain number per unit area was calculated from grain yield and thousand grain weight.

For the 2023/2024 experiment, phenotypic data were analysed using linear mixed-effects models fitted using the residual maximum likelihood (REML) algorithm in Genstat v24 (VSN International). For each trait, the experimental design was modelled using appropriate random effects to account for the identified spatial structure (including block, row and column terms), while fixed effects described genetic factors of interest. Analyses focused on the subset of accessions carrying parental and alternative *Rht-D1* alleles. Fixed effects included parental background (Freiston, Gleam, Paragon or Silverstone), allele class (10 *Rht-D1* alleles), and parental versus alternative *Rht-D1* allele status, together with the interactions amongst these terms. Wald tests were used to assess the significance of all terms. To evaluate the consistency of *Rht-D1* effects, additional models tested whether parental versus alternative *Rht-D1* allele differences varied among allele classes and whether these effects were consistent across parental backgrounds. Where inconsistencies of *Rht-D1* effects were detected, differences were further assessed within individual allele class × parental background combinations. Predicted means, standard errors and standard errors of differences (SEDs) were obtained from the fitted models. Pairwise comparisons between parental and alternative *Rht-D1* allele lines within each class were performed using t-tests based on these estimates. Confidence intervals (95%) for predicted differences were calculated as the estimated mean difference ± (t_0.025, rdf_ × SED), where SED is the standard error of the difference based on the residual variance from the fitted linear mixed-effects model, and rdf is the appropriate denominator (residual) degrees of freedom from the fitted model. Model assumptions were assessed by inspection of residual plots.

Statistical analysis of data from the 2024/2025 and 2025/2026 experiments was performed by fitting similar linear mixed-effects models using the REML algorithm as in 2023/2024, except that parental versus alternative *Rht-D1* allele status was not modelled as a separate factor, since only one parental allele accession was included for each parental background. Instead, allele class was treated as a single factor, to identify variation among allele classes and their interactions with parental genetic background. In 2025/2026, a smaller number of alternative *Rht-D1* alleles were evaluated in Freiston and Silverstone, so genetic effects were assessed using specified contrasts between predicted accession means. Contrasts were performed within parental backgrounds (allele effects relative to the parental class) and comparisons made between backgrounds within each allele class.

### Glasshouse studies

Seedling assays for germination rate, coleoptile length, and root length were performed for Cadenza, *Rht-D1b*, *Rht-A1i*, *Rht-D1i*, and *Rht-D1j* genotypes. For each genotype, 100 seeds were divided into four biological replicates of 25 seeds each. Prior to germination, seeds were surface-sterilised to reduce fungal growth using a 15% bleach solution (comprised of 100 mL bleach, 400 mL deionised water, and 0.5 mL Tween 20). Seeds were agitated in the sterilisation solution for several seconds and left to soak for 15–20 min before being thoroughly rinsed with deionised water.

Seeds were placed onto dampened germination paper approximately 0.5 cm apart, with the germ end oriented downward one-third of the way from the top of the paper. The paper was rolled to maintain seed position, secured with an elastic band and placed into autoclaved water in beakers. The experiment was arranged as a completely randomized design.

To ensure uniform germination, the beakers were placed in a sealed dark box and kept in a cold room at 4 °C overnight for stratification, then transferred to a controlled environment room and maintained in total darkness at a constant temperature of 22 °C for 11 d. After the incubation period, germination rates were assessed. Coleoptile length (measured from the base of the seed to the coleoptile tip) and primary root length were measured to the nearest millimeter.

Root architecture was further analysed in a separate experiment. Seeds were germinated overnight in the dark at 18 °C on moist germination paper in square Petri dishes. Germinated seedlings were transferred to growth pouches made from folded germination paper (Anchor Paper Co., St. Paul, MN, USA) and placed in boxes containing autoclaved water. Plants were grown for 14 d under controlled conditions at 21 °C day/18 °C night temperature and a 16 h photoperiod. Pouches were then opened and photographed using a DSLR camera. Roots for each plant were annotated using Rootnav1, and root architecture data was extracted using Rootnav Viewer 2.0 (Yasrab et al., 2019).

Phenotypic traits were analysed separately using one-way ANOVA with genotype as the fixed effect and using mean values of 25 lines as a biological replicate. Prior to analysis, individual outliers were removed within each group of seedlings that fell outside the 1.5 × interquartile range.

### GA sensitivity assays

Wheat grains were surface sterilised by soaking in 70% EtOH for 5 min and rinsed twice with sterile water, then soaking in 10% commercial bleach with 0.1% (v/v) Tween 20 for 10 min and thoroughly rinsed with sterile water. Grains were transferred to petri dishes lined with sterile filter paper and imbibed in 25 µM paclobutrazol and stored for 3 d at 4 °C in darkness. On the fourth day, grains were sown in trays containing moist vermiculite containing one of 12 GA_3_ concentrations, ranging from 1 pM to 300 µM (Table S3). Ten grains per genotype/dose were planted in a randomly distributed row design. The trays were randomly distributed across shelves in a controlled environment room (16 h photoperiod, 22 °C constant temperature) lit by tungsten fluorescent lamps (500 µmolm^−2^s^−1^). On day 15, the lengths of the leaf sheath and first leaf were recorded.

### *RHT1* base editing

A wheat codon-optimised A-G Cas9 editor was constructed by converting the optimised Cas9Ta gene in plasmid pRRes217.486(Raffan et al., 2021) to a nickase by incorporating the D10A mutation in the RuvC domain (Shen et al., 2014) to generate nCas9Ta. A wheat codon-optimised version of adenosine deaminase (Gaudelli et al., 2017) was synthesised and inserted between the SV40T sequence and nCas9Ta to generate [N-NLS-AD2-2L-nCas9-D10A-bNLS-C]. A 2L linker sequence was added to maintain a set distance between the two domains. *In planta* these sequences were driven by a maize ubiquitin promoter and Nos terminator in the plasmid pRRes220.586. The sgRNA construct was generated as a polycistronic tRNA-gRNA scaffold based on a wheat tRNA-gly gene containing mutations described previously (Dang et al., 2015) to improve stability. The polycistronic sgRNA construct containing six target sites within the *RHT1* genes was generated using methods described previously (Xie et al., 2015) and cloned into a plasmid containing a Rice U3 Pol3 promoter and Pol3 terminator to generate pRRes218.603.

Three sgRNAs targeting the LHR1 subdomain and three targeting the PFYRE subdomain with adjacent NGG PAM sites were selected for their low predicted likelihood of off-target effects and within regions known to contain amino acid substitutions causing height changes.

The three sgRNA at each site were of mixed directions and selected to maximise the number of potential single bases each could edit. The two plasmids together with a third containing a BAR selection gene (Raffan et al., 2021) were precipitated on to gold particles and co-bombarded into immature wheat scutellum/embryos of *Rht-D1j* wheat. Transformed plants were selected using primers for Cas9 and tRNA-sgRNA sequences described previously (Raffan et al., 2021) and edits were detected by Sanger sequencing of homoeologue-specific amplicons generated using the primers listed in Table S1.

Transgenic, non-edited control lines of Cadenza, *Rht-D1j, Rht-A1^Y491H^, Rht-D1^Y493H^, Rht-A1^Y491H^/Rht-D1^Y493H^* and *Rht-D1^Ins^* were selected and selfed to the T_3_ generation for phenotypic characterisation. Two lines derived from independent transgenic events were used for *Rht-A1^Y491H^* and *Rht-D1^Y493H^* genotypes. Individual plants of *RHT1* edited lines were grown in single pots (9 cm × 9 cm) in a randomised complete block design in the glasshouse as 14 replicate blocks. Conditions were 20 °C day/15 °C night temperatures under a 16 h photoperiod supplemented with LED lighting. Plant height at maturity was measured and analysed using a linear model including genotype and replicate block as fixed effects. Estimated marginal means and standard errors were calculated for each genotype and pairwise genotype differences were calculated using LSD values at the 5% significant level.

### *RHT1* diversity in the Watkins collection

*RHT1* haplotypes were compiled, analysed, and visualised using the ‘R’ package geneHapR (Zhang et al., 2023). Accession information, including growth habit, ancestral group, and country of origin from the Watkins collection was previously described (Cheng et al., 2024). Analyses used a set of indels and SNPs filtered using the criteria: Phred quality score >100, depth of coverage >5000, root mean square mapping quality >30, quality-by-depth >10, Fisher strand bias <10, symmetric odds ratio <2, excess heterozygosity <0.01, inbreeding coefficient between –1 and +1, MQ rank sum, read position rank sum and base Q rank sum all between –5 and +5, population missing rate <0.1, allele count – neutral, allele frequency – neutral. Selected Watkins landraces with missing genotype data were obtained from the Germplasm Resource Unit (John Innes Centre, UK) to validate the presence of *Rht-B1b* and *Rht-D1b* alleles using PACE assays (Table S2) and the data added manually. Accessions with heterozygous base calls were excluded from the analysis.

Haplotype associations with plant height were analysed for each *RHT1* gene separately in R (version 4.4). Accessions with missing phenotypic data or missing haplotype calls were excluded prior to analysis. In total, 618 landraces were phenotyped in 2022, 814 in 2023, and 812 in 2025. Haplotypes with fewer than two accessions were also excluded. For each gene, a linear model (haplotype + year + haplotype × year + residual error) was fitted for height data for 2022, 2023 and 2025. The haplotype main effect tested overall differences in plant height among haplotypes and the haplotype × year interaction was used to test whether haplotype effects were consistent across environments. Model assumptions were evaluated by Levene’s test for homogeneity of variance. For all three genes, the haplotype × year interaction was not statistically significant, so haplotype effects were summarised across years. Estimated marginal means and standard errors were calculated for each haplotype using the emmeans package in R and pairwise comparisons among haplotypes were performed using Tukey-adjusted contrasts to control for multiple testing.

### Phylogenetic and population structure analyses

Genomic relationships among accessions were analysed using SNP data from the Watkins collection (Cheng et al., 2024). For local haplotype analysis at the *Rht-D1* locus, high-quality SNPs within a 50 kb window flanking the causal variant (chromosome 4D: 18,781,242) were extracted from VCF files and converted into numeric genotype matrices (coded as 0, 1 and 2 for homozygous reference, heterozygous and homozygous alternate genotypes, respectively). Missing data were handled either by mean imputation or by complete-case filtering (excluding SNPs with missing values), and both approaches were analysed separately. Pairwise genetic distances were calculated using Euclidean distance, and neighbour-joining trees were constructed using the ape package in R.

For genome-wide population structure analysis, principal component analysis (PCA) was performed using linkage disequilibrium (LD)-pruned SNP datasets generated with PLINK v1.9. SNPs from all chromosomes were merged and analysed using the –-pca function, and the first three principal components were visualised in R using ggplot2 and plotly. Target accessions carrying the *Rht-D1b* allele were highlighted in both phylogenetic and PCA analyses to assess their relationships to the broader Watkins collection and to modern cultivars.

## Results

### Natural allelic diversity in wheat *RHT1* genes includes unexploited variants associated with height variation

We surveyed natural variation in *RHT1* genes across the Watkins collection, comprised of 828 bread wheat landraces and 223 modern varieties (Cheng et al., 2024). Among variants that alter amino acid sequences, we identified five *RHT-A1* haplotypes (Fig. 1a, Table S4). A substitution in the conserved VHIID subdomain, G332S (haplotype 2), was common among landraces from ancestral group 6 (AG6) but detected in only two modern cultivars (Table S5, Fig. S1). To test associations between *RHT1* haplotypes and plant height, we analysed phenotypic data from Watkins landraces across three years of field experiments. Landraces carrying haplotype 2 were, on average, 4.0 cm shorter than those carrying the common haplotype 1 (*P* < 0.05, Fig. 1b, Table S6). By contrast, landraces carrying the C-terminal PFYRE-subdomain substitution S477Y (haplotype 3) were, on average, 4.2 cm taller than haplotype 1 landraces (*P* < 0.05, Fig. 1b, Table S6).

**Fig. 1:**
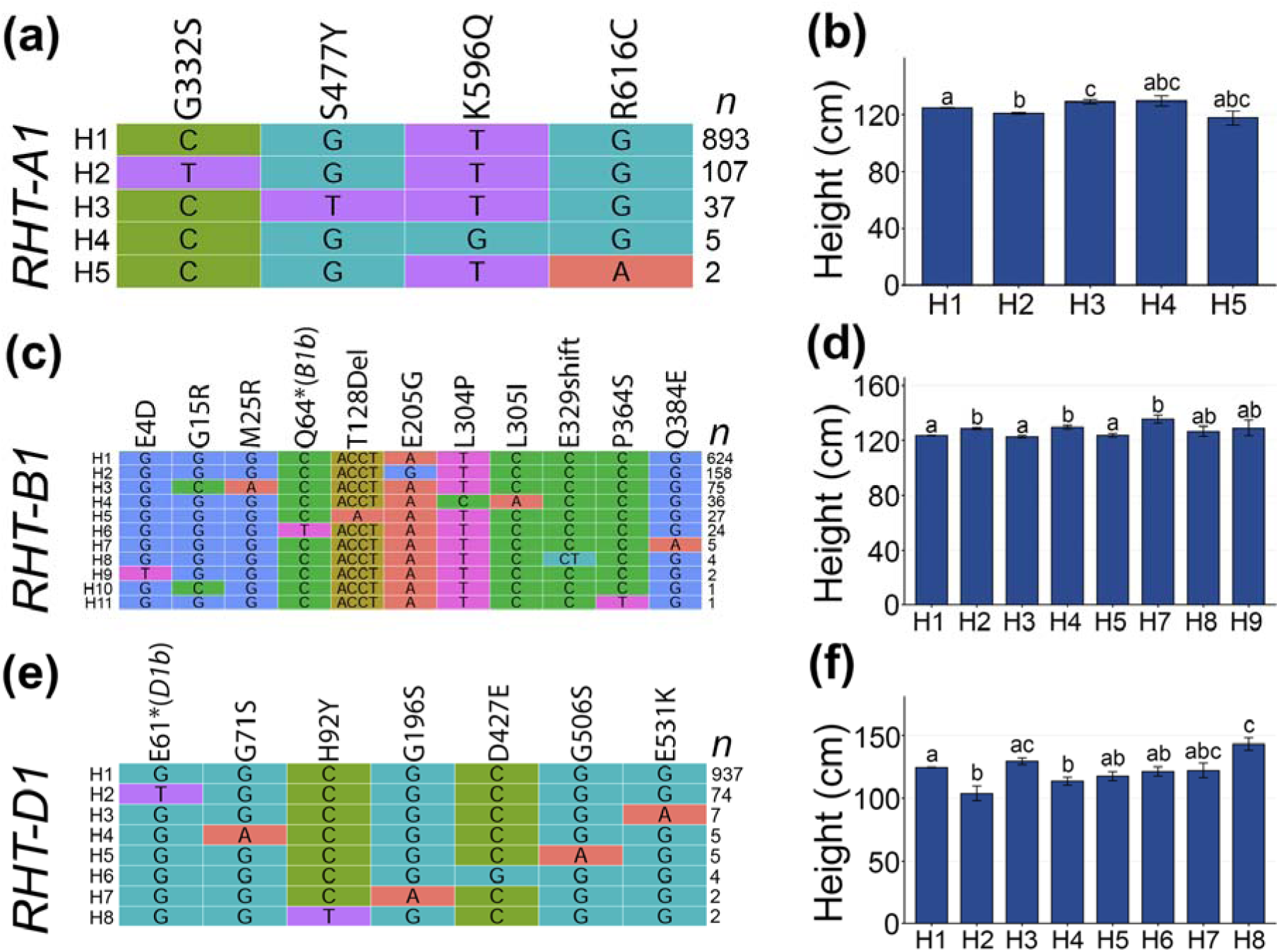
Natural *RHT1* variation in wheat landraces and modern varieties. Haplotype frequency and effect on protein sequence for **(a)** *RHT-A1*, **(c)** *RHT-B1* and **(e)** *RHT-D1* from the Watkins landraces and modern cultivars. **(b, d, f)** Association between *RHT1* haplotype and height in landraces grown across three field seasons. Only landraces were phenotyped. Data was analysed by ANOVA combining height from three field trials. Data represents estimated marginal means ± SE and different letters indicate significant pairwise differences from Tukey’s post-hoc test (*P* = 0.05).

We identified 11 *RHT-B1* haplotypes, including the Green Revolution *Rht-B1b* allele (haplotype 6), which was present in 24 modern varieties but absent from all landraces (Table S5, Fig. S1). Among phenotyped landraces, none of the *RHT-B1* haplotypes was associated with reduced plant height. However, E205G (haplotype 2), L304P/L305I (haplotype 4) and Q384E (haplotype 7) were associated with mean increases in plant height of 5.3-11.9 cm (Fig. 1d, Table S6).

We identified eight *RHT-D1* haplotypes, including the semi-dwarfing *Rht-D1b* allele (haplotype 2). This allele was present in 74 modern varieties and, unexpectedly, in three landrace accessions (WATDE0413 from Tunisia, AG6, WATDE0660 from Afghanistan, AG3 and WATDE0791 from Portugal, AG6) (Table S4 and S5, Fig. S1). Molecular marker analysis confirmed the presence of *Rht-D1b* in WATDE0660 and WATDE0791. In WATDE0413, however, the allele was detected in only a single morphologically distinct plant, suggesting that this individual may represent a contaminant rather than a true landrace carrier of *Rht-D1b*.

To investigate the origin of *Rht-D1b* in WATDE0660 and WATDE0791, we analysed genetic relationships using both genome-wide and locus-specific SNP data. Genome-wide PCA separated modern cultivars from most landraces, consistent with previous studies showing that modern wheat is derived predominantly from AG2 and AG5 (Cheng et al., 2024). Despite carrying *Rht-D1b,* WATDE0660 and WATDE0791 clustered landraces clustered with broader landrace diversity within AG3 and AG6, rather than with modern cultivars (Fig. S2a).

By contrast, PCA using SNPs from a 50 kb region flanking *RHT-D1* showed much greater overlap between landraces and modern cultivars, indicating that this region is less differentiated among accessions than the genome as a whole (Fig. S2b). Although this pattern is consistent with a shared haplotype background across germplasm, the two *Rht-D1b* landraces did not occupy random positions but instead co-localised with modern *Rht-D1b*-carrying cultivars, suggesting specific haplotype similarity rather than diffuse ancestral sharing.

Local haplotype similarity was further supported by a neighbour-joining tree constructed from SNPs within the same 50 kb interval. The two *Rht-D1b* landraces clustered with modern cultivars, including Green Revolution-related lines such as Norin 10, rather than with most other landraces (Fig. S2c). This pattern was consistent across analyses using different SNP subsets, indicating that the haplotypes surrounding *Rht-D1b* in these landraces closely resemble those present in modern breeding material (Fig. S3). Therefore, although the two Watkins accessions retain a genome-wide landrace background, the *Rht-D1b* region is highly similar to modern breeding germplasm, supporting recent introgression as the most likely origin of this allele.

In addition to *Rht-D1b*, we identified a DELLA domain substitution, G71S (haplotype 4), carried by five landraces and associated with a mean height reduction of 11.3 cm relative to haplotype 1 (Fig. 1f, Table S6). Another rare variant, H92Y (haplotype 8), identified in two Spanish landraces (WATDE0353 and WATDE0354), alters the TVHYNP motif to TVYYNP (Fig. 1e). Unexpectedly, these landraces were, on average, 18.5 cm taller than those carrying haplotype 1 (*P* < 0.05, Fig. 1f, Table S6). Analysis of two small biparental F_2_ populations derived from crosses between these landraces and the spring wheat cultivar Paragon (*Rht-D1a*) showed no consistent effect of the H92Y substitution on plant height (Fig. S4, Table S7). The SAW-domain substitution E531K (haplotype 3) was also associated with increased height, and the seven landraces carrying this haplotype were, on average, 4.5 cm taller than those carrying haplotype 1 (Fig. 1f, Table S6).

Taken together, these analyses identify previously unexploited natural variation in all three *RHT1* homoeologues associated with plant height. However, given the low frequency of several haplotypes and the potential confounding effects of population structure, further genetic characterisation will be necessary to validate their effects on plant phenotype.

### Characterisation of novel N-terminal *RHT1* alleles in wheat

To expand *RHT1* allelic diversity, we screened a sequenced, chemically mutagenised population of Cadenza, a variety carrying wild-type *RHT1* alleles, for N-terminal mutations. In *RHT-A1*, we identified a line carrying a C-to-T substitution at nucleotide 169 which introduces a premature stop codon at amino acid 59 within the DELLA domain and named this allele *Rht-A1i* (Table 1). This premature stop codon lies three and four amino acids upstream of the *Rht-D1b* and *Rht-B1b* alleles, respectively, and at the equivalent position as the stop codon in *Rht-B1p* (Fig. 2a). In *RHT-D1*, we selected two lines carrying different missense mutations at the same codon: G45R (*Rht-D1i*) and G45E (*Rht-D1j*) (Table 1, Fig. 2a).

**Fig. 2:**
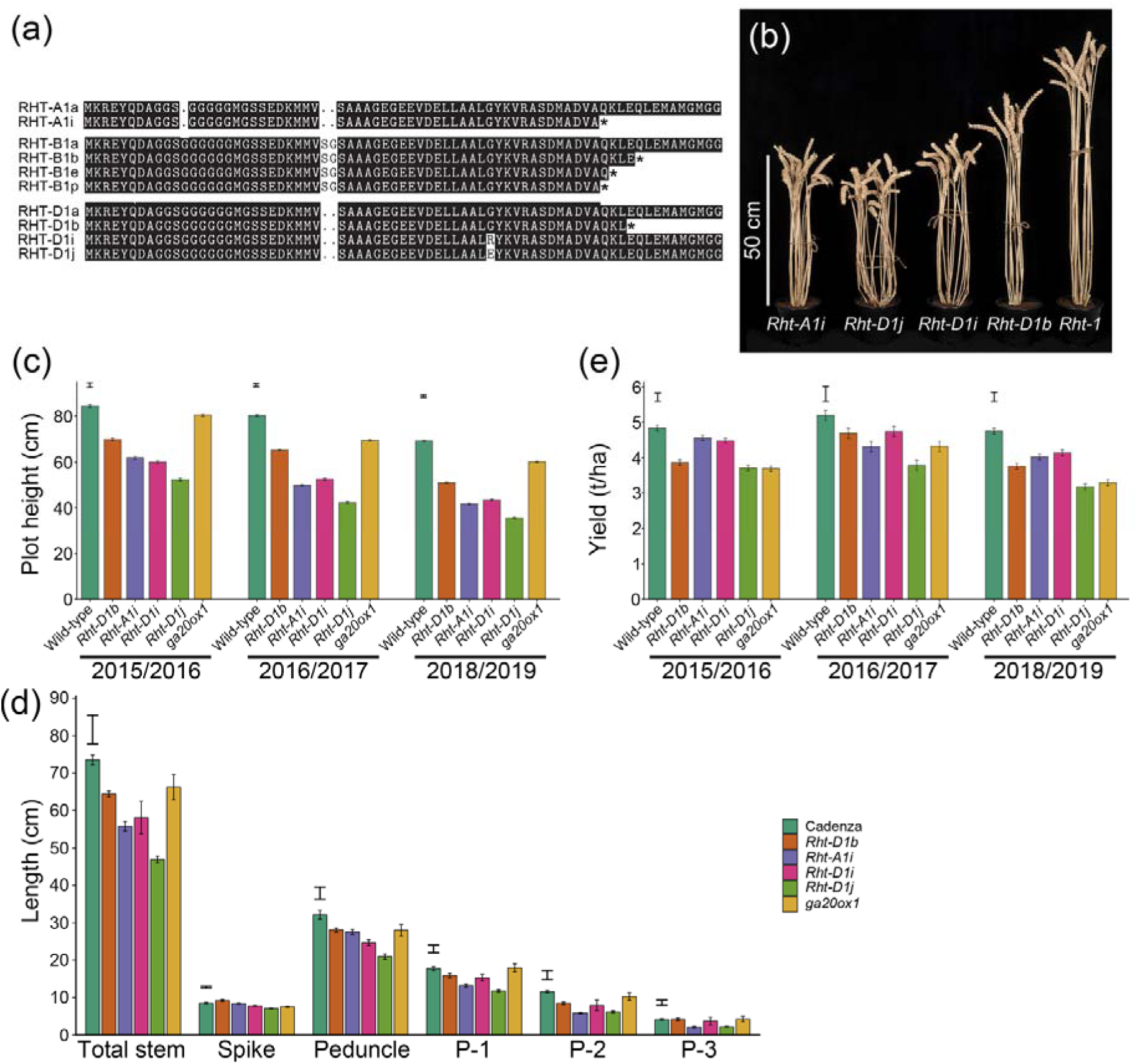
Novel N-terminal *RHT1* alleles confer enhanced dwarfing and altered agronomic performance. **(a)** Amino acid alignment of proteins encoded by natural and induced *RHT1* alleles. Asterisks indicate premature stop codons. **(b)** Representative glasshouse-grown plants carrying *Rht-A1i*, *Rht-D1j* and *Rht-D1i* lines compared with *Rht-D1b* and wild-type *Rht-D1a* plants. **(c)** Plot height of lines carrying novel *RHT1* alleles evaluated over three years of field trials **(d)** Total stem length, spike length and individual internode lengths of field-grown plants in the 2015/2016 trial. P-1, P-2 and P-3 indicate the first, second and third internodes below the peduncle **(e)** Grain yield of lines evaluated in the same three field trials. Values represent emmeans ± SE. Bars indicate LSD at 5% significance level. All lines are in the Cadenza background.

**Table 1:**
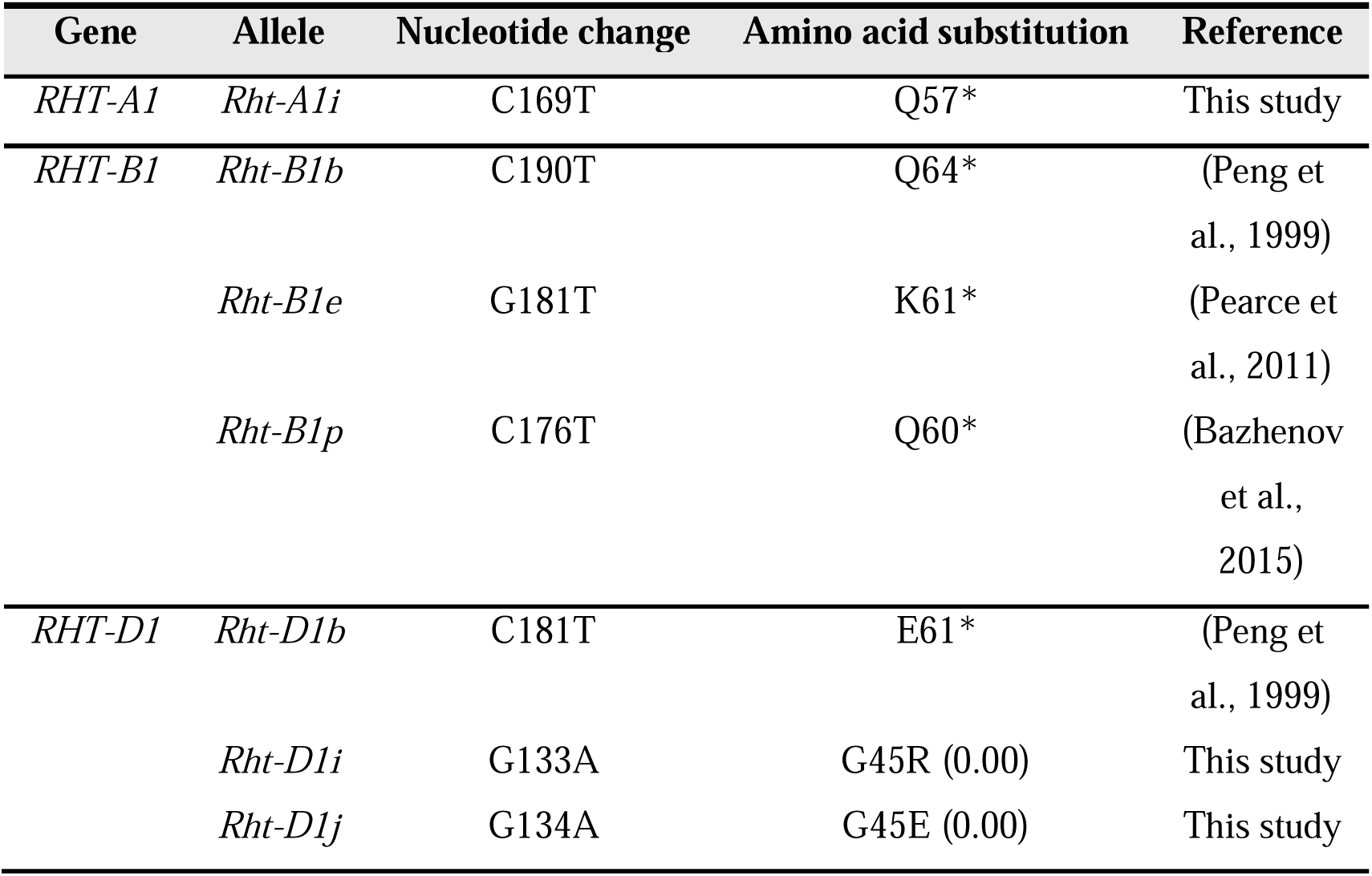
Induced and natural N-terminal allelic variation in *RHT1* genes. Sorting Intolerant From Tolerant (SIFT) scores are in parentheses, where values less than 0.05 indicate the amino acid substitution is predicted to disrupt protein function.

| **Gene** | **Allele** | **Nucleotide change** | **Amino acid substitution** | **Reference** |
|---|---|---|---|---|
| *RHT-A1* | *Rht-A1i* | C169T | Q57* | This study |
| *RHT-B1* | *Rht-B1b* | C190T | Q64* | (Peng et al., 1999) |
|  | *Rht-B1e* | G181T | K61* | (Pearce et al., 2011) |
|  | *Rht-B1p* | C176T | Q60* | (Bazhenov et al., 2015) |
| *RHT-D1* | *Rht-D1b* | C181T | E61* | (Peng et al., 1999) |
|  | *Rht-D1i* | G133A | G45R (0.00) | This study |
|  | *Rht-D1j* | G134A | G45E (0.00) | This study |

GA sensitivity assays showed *Rht-A1i* seedlings had reduced GA_3_ responsiveness, similar to the GA-insensitive *Rht-D1b* control (Fig. S5, Table S3). By contrast, *Rht-D1i* and *Rht-D1j* seedlings showed greater elongation than *Rht-D1b* at higher GA_3_ concentrations, indicating that these alleles retain partial responsiveness to GA (Fig. S5, Table S3).

In the glasshouse, all three novel *RHT1* alleles conferred a greater height reduction than *Rht-D1b,* with *Rht-D1j* the most severe (Fig. 2b). We evaluated these alleles in field trials over three years alongside wild-type Cadenza, *Rht-D1b* and *ga20ox1* control genotypes (Ndreca et al., 2024). Across all years, each novel allele significantly reduced plant height relative to both wild-type Cadenza and *Rht-D1b* (Fig. 2c, Table S8). As in the glasshouse, *Rht-D1j* conferred the greatest height reduction, producing plants that were 38.1 – 48.6% shorter than Cadenza depending on the year (Fig. 2c). Plants carrying *Rht-A1i* were significantly shorter than those carrying *Rht-D1i* in 2016/2017 and 2018/2019 trials (Fig. 2c, Table S8). Although all three novel alleles significantly reduced the length of every internode, there relative effects along the stem were different. *Rht-D1i* and *Rht-D1j* had the largest proportional effect on peduncle length, whereas *Rht-A1i* had a greater proportional effect on the lower internodes (Fig. 2d, Table S8).

Harvest index was significantly higher in lines carrying *Rht-A1i* and *Rht-D1i* alleles than in wild-type Cadenza or *Rht-D1b* lines in all three years (Fig. S7f), demonstrating that these alleles improve the efficiency of biomass partitioning to the grain. However, lines carrying the three novel *RHT1* alleles were all lower-yielding than wild-type Cadenza, although not all contrasts were statistically significant (Fig. 2e). Spikelet number was unaffected, but all three alleles reduced thousand grain weight (TGW), with the effect strongest for *Rht-D1j* (Fig. S7, Table S8). *Rht-D1i* and *Rht-D1j* also significantly increased Hagberg Falling Number, an indirect measure of grain –amylase activity, compared to all other genotypes, and both exhibited a slightly lower germination rate (Fig. S7 and Fig. S8, Table S8 and S9).

In seedling assays, all mutant lines had shorter coleoptiles than wild-type Cadenza, with the greatest reduction again observed in *Rht-D1j* (Fig. S8, Table S9). Primary root length was unaffected (Fig. S9). Analysis of seedling root architecture showed that *Rht-D1i* conferred a wider and deeper seedling rooting system despite an overall reduction in root length (Fig. S9, Table S10). The other novel *RHT1* alleles did not affect root length but reduced overall root system volume (Fig. S9, Table S10).

Taken together, these results show that a premature stop codon in the *RHT-A1* DELLA domain confers a semi-dwarfing phenotype similar to *Rht-D1b*, and that altering the position or nature of N-terminal RHT1 mutations can differentially affect DELLA function, producing distinct effects on plant height, grain traits and seedling development.

### Intragenic *RHT1* suppressor mutations generate intermediate semi-dwarf phenotypes

To further expand *RHT1* allelic diversity, we performed a targeted forward genetic screen for variants with intermediate dwarfing effects. We generated EMS-mutagenised populations in the *Rht-A1i*, *Rht-D1i* and *Rht-D1j* Cadenza backgrounds, then screened across multiple field trials for suppressor mutations that increased plant height. This identified a collection of lines carrying C-terminal mutations in *RHT-A1* and *RHT-D1* that partially restored stem elongation (Table 2, Table S11).

**Table 2:** Intragenic suppressor alleles identified in the *Rht-A1i, Rht-D1i* and *Rht-D1j* backgrounds and selected for evaluation in field trials. For each allele, the nucleotide substitution, predicted amino acid change, affected RHT1 protein subdomain and Sorting Intolerant From Tolerant (SIFT) scores are shown. SIFT scores <0.05 indicate substitution predicted to disrupt protein function. A complete list of all identified intragenic *RHT1* alleles is provided in Table S11

| **Allele** | **Intragenic mutation** |  |  |  |
|  | **Nucleotide** | **Amino Acid** | **SIFT** | **Domain** |
|---|---|---|---|---|
| *Rht-A1i* | C169T | Q57* | - | DELLA |
| *Rht-A1i.5* | C1591T | L513F | 0 | SAW |
| *Rht-A1i.9* | G800A | G267D | 0.21 | LHR1 |
| *Rht-A1i.13* | C821T | A274V | 0.03 | LHR1 |
| *Rht-A1i.14* | G830A | G277D | 0.05 | LHR1 |
| *Rht-D1i* | G133A | G45R | 0 | DELLA |
| *Rht-D1i.1* | C1070T | A357V | 0 | VHIID |
| *Rht-D1i.2* | C1060T | L354F | 0.01 | VHIID |
| *Rht-D1j* | G134A | G45E | 0 | DELLA |
| *Rht-D1j.1* | G851A | R284H | 0.05 | LHR1 |
| *Rht-D1j.2* | G1214A | R405H | 0.15 | LHR2 |
| *Rht-D1j.3* | G838A | E280K | 0.01 | LHR1 |
| *Rht-D1j.4* | G806A | G269D | 0.33 | LHR1 |
| *Rht-D1j.5* | C725T | A242V | 0 | LHR1 |
| *Rht-D1j.6* | C842T | A281V | 0.02 | LHR1 |
| *Rht-D1j.7* | G1604A | G535D | 0.01 | SAW |
| *Rht-D1j.8* | G1414A | E472K | 0 | PFYRE |
| *Rht-D1j.9* | C1484T | T495I | 0.01 | PFYRE |
| *Rht-D1j.10* | C827T | A276V | 0.04 | LHR1 |
| *Rht-D1j.11* | G836A | G279D | 0.04 | LHR1 |
| *Rht-D1j.12* | G757A | A253T | 0.11 | LHR1 |
| *Rht-D1j.13* | C1481T | S494F | 0 | PFYRE |
| *Rht-D1j.14* | G1655A | R552H | 0.01 | SAW |

In the *Rht-A1i* background, we identified 18 intragenic suppressor lines, three carrying premature stop codons and 15 carrying missense mutations, mostly in the LHR1 and PFYRE subdomains. Six of these mutations have been previously identified at the corresponding position in *RHT-B1* in a sodium azide screen for intragenic suppressors of *Rht-B1c* (Table S11) (Chandler and Harding, 2013).

In the *Rht-D1i* background we selected two lines carrying VHIID subdomain amino acid substitutions (Table 2). In the *Rht-D1j* background, we identified 15 induced amino acid substitutions, also concentrated in the LHR1 and PFYRE subdomains, that conferred a range of intermediate height phenotypes (Fig. 3a, b). A subset of these lines was further evaluated in the field (Table 2).

**Fig. 3:**
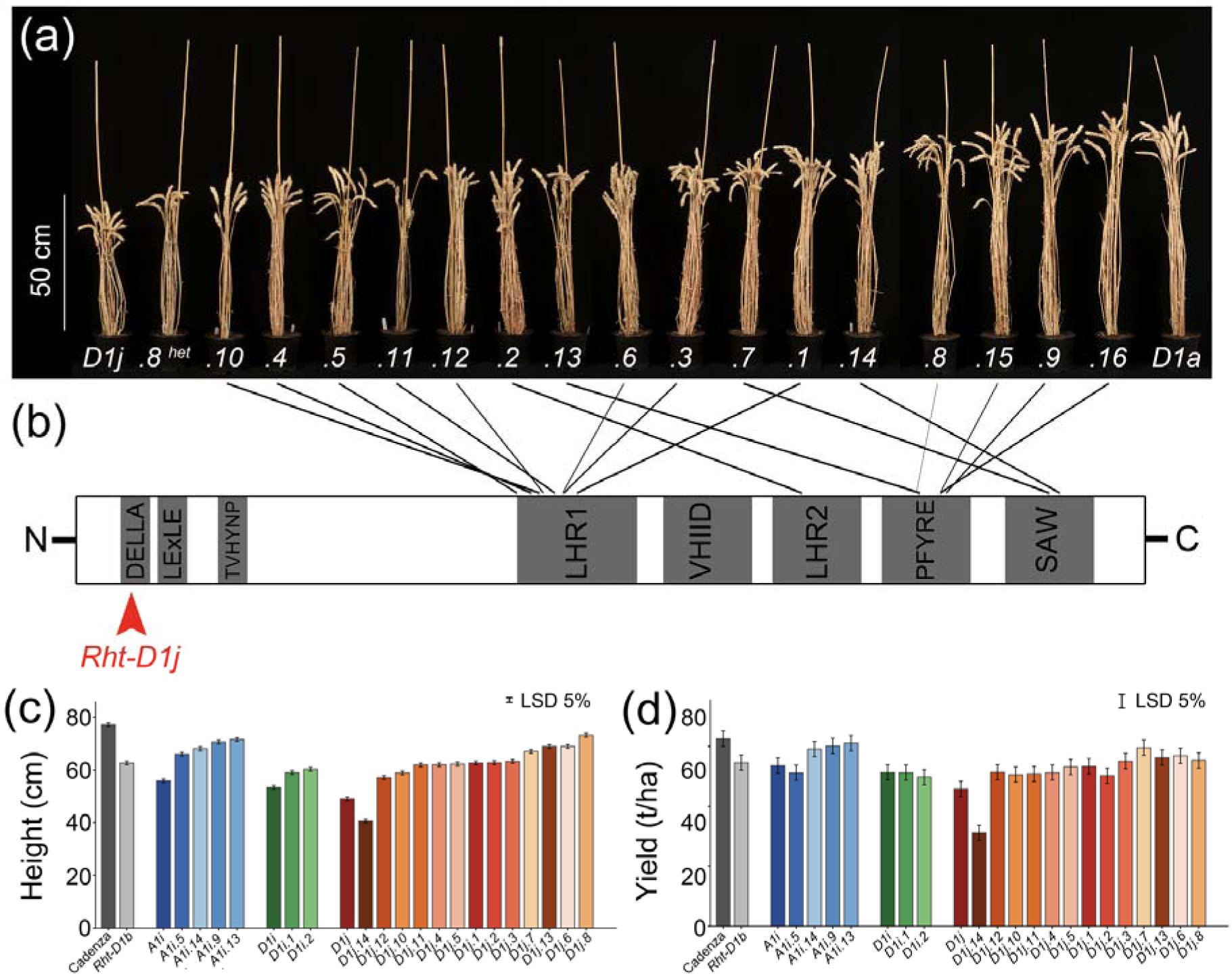
Intragenic suppressor mutations in *RHT1* produce intermediate dwarfing phenotypes and alter agronomic performance. **(a)** Representative glasshouse-grown plants carrying intragenic suppressor mutations in the *Rht-D1j* background. The parental *Rht-D1j* and wild-type *Rht-D1a* plants are shown for comparison. **(b)** Schematic representation of the RHT-D1 protein showing the approximate positions of amino acid substitutions identified in each suppressor lines. **(c)** Plot height and **(d)** yield from the 2020/2021 field experiment for intragenic suppressor lines. Values represent emmeans ± SE. Bars indicate LSD at the 5% significance level. All lines carry homozygous *Rht1* alleles in the Cadenza background except *Rht-D1j.8* for which the heterozygote line is also shown, labelled “*.8* het”.

We evaluated four *Rht-A1i* suppressor lines, two *Rht-D1i* suppressor lines and 13 *Rht-D1j* suppressor lines across two years of field trials. Lines were grown alongside their respective parental genotypes, with wild-type Cadenza and *Rht-D1b* included as controls. All suppressor lines were significantly taller than their parental genotypes, although the effect varied strongly by allele (Fig. 3c, Table S12). For example, in the 2020/2021 experiment, compared with *Rht-D1j* (49.1 cm), suppressor lines ranged in height from 57.2 cm for *Rht-D1j.12* to 73.3 cm for *Rht-D1j.8* (Fig. 3c, Table S12). Similar height-restoring effects were observed for *Rht-A1i* and *Rht-D1i* suppressor alleles, and these effects were consistent across both years (Fig. 3c, Fig. S10a).

The *Rht1* alleles strongly affected yield components. Alleles with the strongest dwarfing effect were associated with a greater increase in grain number and greater reduction in grain size, consistent with established effects of *Rht-D1b* (Fig. S10c-f). However, neither *Rht-D1b* nor any of the alternative height-reducing alleles increased yield relative to wild-type Cadenza (Fig. 3d, Table S12). Although the main physiological effect of *Rht1* alleles is to increase grain number, this trait was only weakly correlated with yield in the current experiment. This suggests that, in the Cadenza background, increased grain number did not compensate for the accompanying reduction in grain size, resulting in lower overall yields (Fig. 3d).

Taken together, these results show that intragenic *RHT1* mutations can fine-tune plant height and alter agronomic performance by differentially modifying C-terminal DELLA subdomain function.

### Targeted base editing expands functional variation at the *Rht-1* loci

The suppressor screens showed that C-terminal *RHT1* substitutions can partially restore stem elongation in a dwarf background. As a proof of concept, we tested whether novel alleles with similar phenotypic effects could be engineered directly through targeted base editing. A wheat-optimised G-to-A base editor was constructed together with a plasmid carrying six multiplexed tRNA-sgRNAs targeting two conserved regions: the A3 α-helix in the LHR1 subdomain and the A10 α-helix in the PFYRE subdomain. These constructs were co-transformed into the Cadenza *Rht-D1j* background.

Although no edits were detected in the LHR1 target region, multiple independent lines carried PFYRE-subdomain edits in *RHT-A1* and *RHT-D1* (Fig. 4a, b). No edits were detected in *RHT-B1*, likely because a SNP disrupted the target site. Editing occurred at a single position in *RHT-A1* and *RHT-D1*, generating the tyrosine-to-histidine substitutions Y491H in RHT-A1 and Y493H in RHT-D1 (Fig. 4a, b). One line also carried a 21-nucleotide insertion at the same position in *RHT-D1*, producing a seven-amino-acid in-frame insertion (Fig. 4b).

**Fig. 4:**
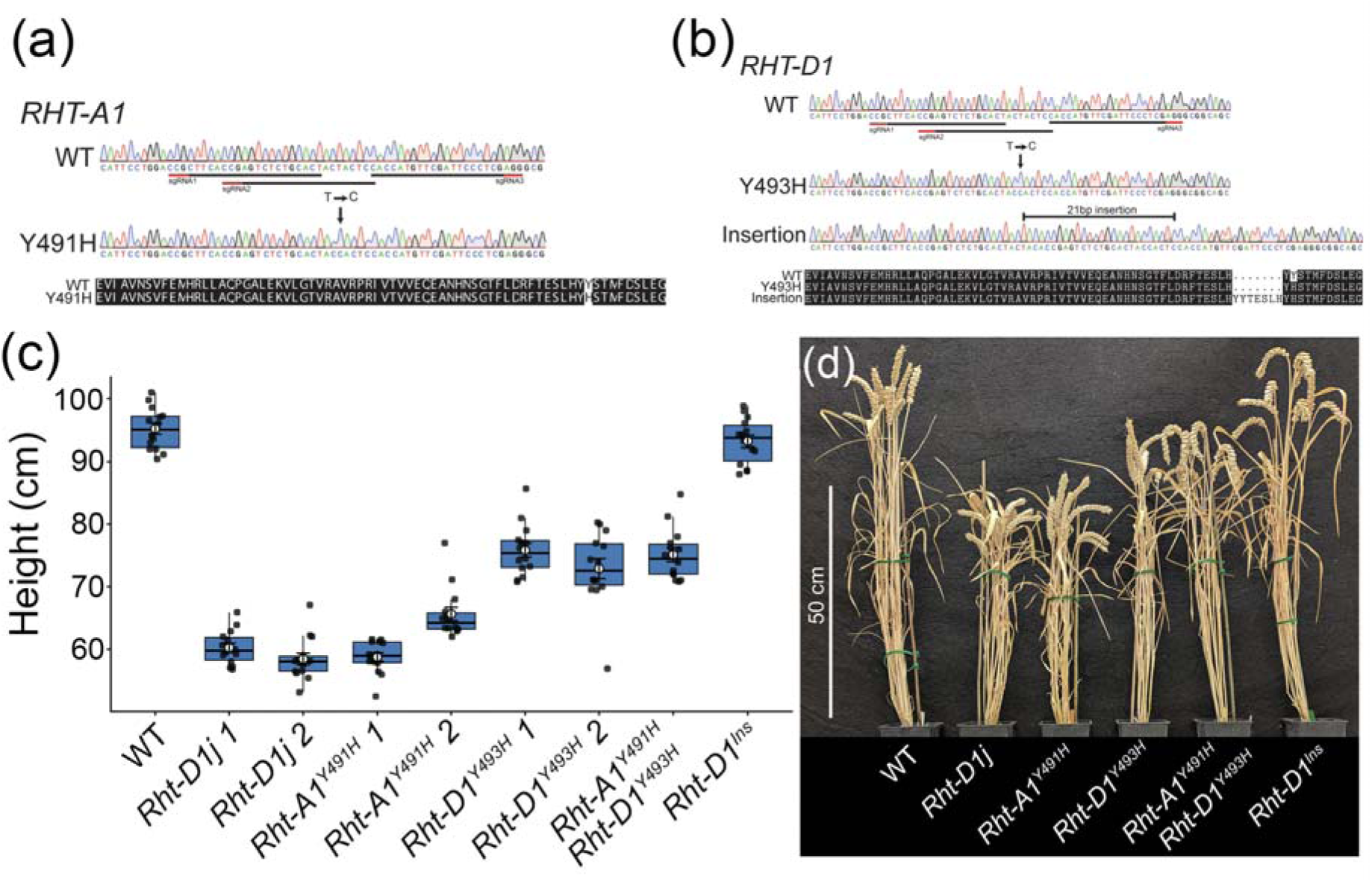
Targeted base editing of the PFYRE subdomain generates novel *RHT1* alleles with altered height phenotypes in the glasshouse. Base editing of conserved residues within the PFYRE domain of **(a)** *RHT-A1* and **(b)** *RHT-D1*. Sanger sequencing chromatograms showing wild-type and edited alleles are shown with the corresponding amino acid sequences. sgRNA target sites are indicated with black lines and ‘NGG’ PAM sequences are highlighted in red. **(c)** Height of wild-type and edited *RHT1* lines grown in a randomised complete block design in the glasshouse. Boxplots show the median and interquartile range for each genotype (*n* = 14), with points representing individual plants. **(d)** Representative glasshouse-grown plants carrying edited *RHT1* alleles compared to wild-type and *Rht-D1j* plants.

In the glasshouse, T_3_ lines homozygous for *Rht-D1^Y493H^* were 15.0 cm taller than the *Rht-D1j* parental line, while lines carrying both *Rht-A1^Y491H^* and *Rht-D1^Y493H^* were approximately 15.7 cm taller (Fig. 4c, d). By contrast, lines carrying *Rht-A1^Y491H^* alone were only approximately 2.9 cm taller, suggesting that the height restoration was driven primarily by *Rht-D1^Y493H^* (Fig. 4c, Table S13). Lines homozygous for the *RHT-D1* in-frame insertion (*Rht-D1^ins^*) were significantly taller than both the *Rht-D1j* parent and *Rht-A1^Y491H^* mutants (Fig. 4c).

Together, these results demonstrate the feasibility of using targeted base editing to expand functional variation at the wheat *Rht-1* loci, including the generation of variants not possible with EMS mutagenesis.

### Alternative *RHT1* alleles differentially affect height, yield and phenology across wheat backgrounds

To test the effects of alternative *Rht-D1* alleles across different genetic backgrounds, we introgressed ten alleles into four wheat varieties: three UK winter cultivars carrying *Rht-D1b* (Gleam, Silverstone and Freiston) and one spring cultivar carrying *Rht-D1a* (Paragon).

In 2023/2024, we evaluated lines carrying alternative *Rht-D1* alleles under field conditions alongside their corresponding null segregants carrying the parental *Rht-D1* allele for each variety × allele combination. Alternative alleles had significant effects on plant height (*P* < 0.001, Table S14) and these effects differed among alleles (allele × genotype interaction, *P* < 0.001, Table S14). When replacing *Rht-D1b*, six alternative alleles reduced height and four increased height relative to the parental allele, whereas all ten alleles reduced height relative to *Rht-D1a* in Paragon (Fig. 5a). Allelic effects also varied by genetic background, as shown by significant background × genotype and three-way interactions (Wald χ² = 124.0, *P* < 0.001, Table S14).

**Fig. 5:**
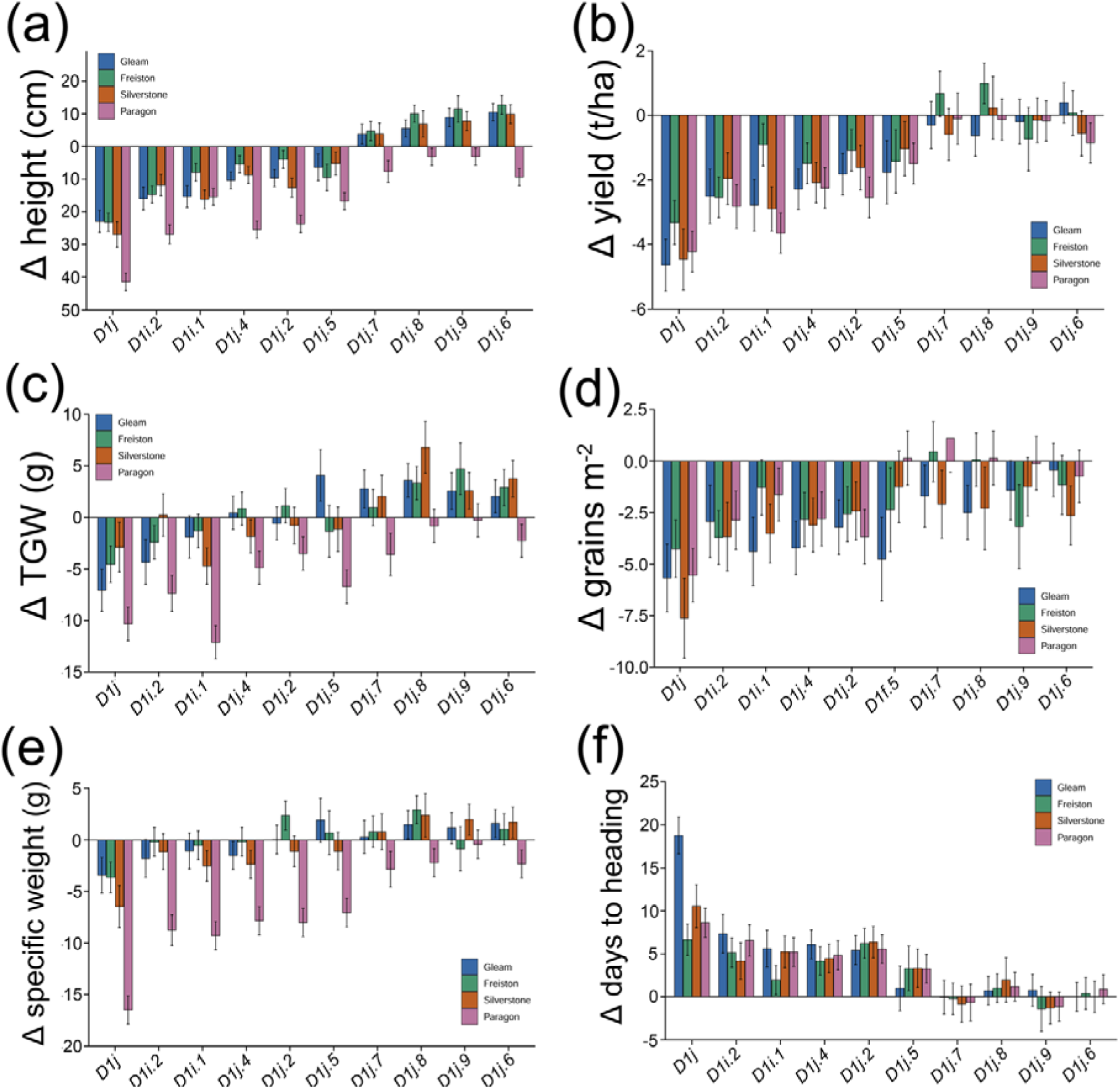
Background-dependent effects of alternative *RHT1* alleles on plant height, grain yield and phenology. Effects of alternative *RHT-D1* alleles on **(a)** plant height, **(b)** Grain number, **(c)** TGW, **(d)** yield, **(e)** specific weight and **(f)** heading date across four wheat varieties in the 2023/2024 field trial. Values represent differences in emmeans relative to the parental allele in each background (*Rht-D1b* for Gleam, Silverstone and Freiston, *Rht-D1a* for Paragon), with error bars representing 95% confidence intervals (mean ± t × SED; t based on the denominator degrees of freedom). Alleles are ordered by increasing height effect in the Gleam background. Heading date measured as days to GS61.

*Rht-D1* allele and genetic background also both significantly affected yield and its component traits (Fig. 5, Table S14). As observed in Cadenza, all alternative height-reducing alleles in the Paragon background reduced yield relative to the parental *Rht-D1a* allele (Fig. 5b). In the other three varieties, the strongest dwarfing alleles reduced both grain number and grain size, resulting in significant yield penalties (Fig. 5b-d). By contrast, moderate dwarfing alleles such as *Rht-D1j.7* and *Rht-D1j.8* performed best. Compared to the parental *Rht-D1b* allele, these alleles conferred only a slight reduction in grain number while increasing grain weight and, in Freiston and Silverstone backgrounds, increased yield (Fig. 5b-d, Table S14). *Rht-D1j.7* and *Rht-D1j.8* also conferred a small increase in specific weight and had only minor effects on heading date compared to *Rht-D1b* (Fig. 5e, f). Similar patterns were observed in 2024/2025, although in this trial the alternative alleles were compared relative to a single parental control line for each variety, rather than their corresponding null segregants (Fig. S11, Table S15). Further evaluation of selected alleles in 2025/2026 showed that *Rht-D1j.7* again increased yield in Silverstone (by 0.67 t/ha), although this difference was not statistically significant (Fig. S12, Table S16).

## Discussion

First deployed in the 1960s, the semi-dwarfing *Rht-B1b* and *Rht-D1b* alleles remain widely used in modern wheat breeding despite well-documented pleiotropic effects (Jatayev et al., 2020). Approximately 43% of modern cultivars screened in our study carried one of these alleles (Table S5), consistent with previous surveys of different germplasm collections (Guedira et al., 2010; Tian et al., 2022; Gill et al., 2026). To broaden the genetic variation available beyond these two alleles, we expanded the *RHT1* allelic series by screening natural variation, generating chemically induced mutants and using targeted base editing. The resulting publicly accessible genetic resource includes alleles with diverse effects on plant height and other agronomic traits, providing new opportunities to characterise DELLA function in polyploid wheat and to expand the range of dwarfing alleles available for crop improvement.

### Natural diversity at the *RHT1* loci

We identified several natural *RHT1* variants that were rare or absent from modern cultivars. These include the G332S substitution in the VHIID subdomain of RHT-A1 and the G71S substitution in the DELLA domain of RHT-D1, both associated with reduced plant height in landraces (Fig. 1). However, the low frequency of some variants and the potential confounding effects of population structure means that it will be important to validate the phenotypic effects of individual variants. We have initiated crosses to introgress the G332S and G71S variants into elite wheat varieties and are developing BC_2_F_2_ populations carrying the H92Y variant to characterise its effect on height in a more uniform genetic background (Fig. S4).

### Homoeologue-specific growth regulation and GA responsiveness

The chemically induced *Rht-A1i*, *Rht-D1i* and *Rht-D1j* alleles can be used to study how different homoeologues and mutations types affect DELLA-mediated growth regulation. Despite carrying premature stop codons within five amino acids of one another, *Rht-A1i* conferred a greater height reduction than *Rht-D1b* and had a proportionally greater effect on lower internode elongation (Fig. 2a, d). This might reflect homoeologue-specific differences in RHT1 contributions to growth regulation. Consistent with this, *Rht-D1b*, but not *Rht-B1b*, was recently shown to promote seedling root growth (Wang et al., 2025), suggesting that individual homoeologues may have distinct developmental effects. The expanded allelic series represent a set of genetic materials to investigate homoeologue-specific regulation of growth, including the introduction of equivalent mutations into different homoeologues and the generation of higher-order mutants combining mutations across multiple homoeologues.

The different types of mutations within the DELLA domain can also be used to investigate links between RHT1 protein abundance, GA responsiveness and growth repression. The semi-dwarfing *Rht-B1b* and *Rht-D1b* alleles carry premature stop codons but produce N-terminally truncated proteins through translational reinitiation at a downstream AUG codon (Peng et al., 1999; Van De Velde et al., 2021). By contrast, *Rht-D1i* and *Rht-D1j* carry amino acid substitutions within the DELLA domain (Fig. 2a). Despite their more severe dwarfing phenotypes, seedlings carrying these alleles exhibited greater GA_3_-induced elongation than those carrying *Rht-D1b* (Fig. S5). These alleles could therefore be used to test whether these mutations differentially affect RHT1 protein stability or the growth-repressing activity of the encoded proteins. Quantifying RHT1 protein levels and their response to GA treatment using anti-DELLA antibodies would help to test these effects.

### Functional characterisation of conserved DELLA subdomains

Intragenic suppressor mutations affecting conserved GRAS domains are valuable genetic tools to study the molecular basis of DELLA-mediated growth repression. For example, we identified VHIID subdomain substitutions associated with reduced height (G332S in landraces, Fig. 1b), as well as others conferring increased height (*Rht-D1i.1* and *Rht-D1i.2*, Fig. 3c). These lines can be used to study the function of this subdomain in DELLA-mediated growth repression, including its previously characterised role in regulating DELLA stability (Dill et al., 2004; Muangprom et al., 2005).

Consistent with earlier studies, height-increasing intragenic suppressor mutations were concentrated in the PFYRE, LHR1 and SAW subdomains, highlighting the importance of these regions for DELLA-mediated growth repression (Chandler and Harding, 2013). Several mutations identified in our screen correspond to substitutions previously characterised in other plant species. For example, the strongest height-increasing allele, *Rht-D1j.6,* carries an A281V substitution in the LHR1 subdomain, equivalent to the *Arabidopsis rga^A268V^* allele that disrupts interactions with transcription factors (Huang et al., 2023). Other LHR1 substitutions conferred milder increases in height, providing a series of alleles with a range of phenotypes to test the specificity and function of RHT1-transcription factor interactions, including *IDD5* (Sokolowska et al., 2026).

Similarly, substitutions in the PFYRE and SAW subdomains can be used to investigate different aspects of DELLA function. In *Arabidopsis*, mutations in the PFYRE subdomain disrupt interactions with histone H2A (Huang et al., 2023) and in rice, residues in this subdomain mediate interactions with components of the GA-dependent degradation complex (Hirano et al., 2012). Therefore, the *Rht-D1j.13* allele, which carries the equivalent substitution (S494F) to the *Arabidopsis rga-11* mutant, can be used to investigate the conservation of chromatin-associated DELLA regulation in wheat. We also found that mutations affecting different amino acids within the SAW subdomain confer variable effects on height (Fig. 4). These lines could be used to test the role of this subdomain in mediating intra-protein interactions between the DELLA and GRAS domains and their function in modifying GID1 binding and DELLA activity (Dahal et al., 2025; Islam et al., 2025; Xue et al., 2026).

Although we did not determine the molecular effects of individual substitutions in the current study, the diversity of mutations within conserved RHT1 subdomains and their contrasting phenotypic effects provide a resource for targeted analyses of protein stability, protein-protein interactions and downstream transcriptional regulation. Such studies will help determine whether specific aspects of DELLA activity can be modified independently to alter distinct developmental and agronomic traits.

### Exploiting *RHT1* allelic diversity for wheat improvement

Our expanded *RHT1* allelic series provides breeders greater flexibility to modify plant architecture. The increased yield and harvest index associated with several intermediate-height alleles such as *Rht-D1j.7* and *Rht-D1j.8* in different genetic backgrounds demonstrate the potential agronomic value of this variation. Further evaluation across a broader range of environments and management systems will help determine the value of different alleles for specific breeding objectives, including improving lodging resistance, reducing reliance on plant growth regulators (Chantry et al., 2025) and improving nitrogen use efficiency through effects on biomass production and partitioning. These alleles may also be valuable in hybrid wheat breeding, where different *RHT1* allelic combinations in parental lines could optimise plant height while maintaining traits required for hybrid seed production, including anther elongation and extrusion (Schierenbeck et al., 2024).

This *RHT1* allelic series can also be used to test whether the effects of DELLA proteins on distinct developmental and agronomic traits can be modified independently, thus mitigating some of the pleiotropic effects associated with current semi-dwarfing alleles. In barley, mutations in different subdomains of the ortholog SLN1 can modify grain or meristem size independently of stem elongation (Chandler and Harding, 2013; Serrano-Mislata et al., 2017). In the current study, *Rht-D1i* and *Rht-D1j* consistently increased Hagberg Falling Number relative to *Rht-D1b*, as reported previously for *Rht-B1c* (Van De Velde et al., 2017). The identification of alleles with distinct effects on plant height and traits related to grain quality could be applied both to understand RHT1-regulated pathways in different tissues and as an agronomically valuable allele to improve pre-harvest sprouting resistance (Van De Velde et al., 2017).

We found that genetic background significantly modifies *RHT1* allelic effects, emphasising the importance of field testing across diverse elite backgrounds and environments. Despite backcrossing, residual EMS-induced mutations may have contributed to some of the observed phenotypes. Our base editing experiments provided proof of concept for a complementary approach to introduce novel *RHT1* alleles, including those not possible to generate through chemical mutagenesis. Although characterisation of off-target effects and validation in field trials will be necessary to fully test the potential of these alleles, our results suggest this is a promising approach to directly introduce *RHT1* alleles into elite cultivars and to characterise their effects in a more uniform genetic background without the need for repeated backcrossing.

The Delivering Sustainable Wheat programme, funded by the UK Biotechnology and Biological Sciences Research Council, provides a model for translating the *RHT1* alleles into breeding programmes. The *RHT-D1* introgression lines developed here are now being evaluated by commercial breeding partners in multi-site trials. These alleles have also been incorporated into breeding lines at CIMMYT in Obregon, Mexico, where *Rht-B1b* and *Rht-D1b* alleles were first widely deployed during the Green Revolution, linking this new generation of semi-dwarfing alleles to their historical origins.

## Acknowledgements

We thank Simon Orford and Noam Chayut at the John Innes Centre Germplasm Resources Unit, a National Bioscience Research Infrastructure supported by the UKRI-BBSRC, grant number BBS/E/JI/23NB0001 for conserving and supplying germplasm through www.seedstor.ac.uk. ChatGPT models were used in R programming to assist in editing scripts to generate statistical outputs and figure generation.

## Author contributions

SGT, MR, DM, AKH, ALP, AR, MJH, RB, SG, PH and SP designed the research; SGT, MR, RAR, AKA, DM, MJC, JF, AP, AKH, ALP, SC, MLW, RA, CS, DS, MC, and AB performed the research; SGT, MR, RAR, AKA, DM, AR, AB, RB, TLN, AM, SG and SP analysed, collected and/or interpreted data; SP and PH wrote the manuscript.

## Data availability

All data generated in this study are available within the manuscript and supporting information sections. All wheat lines developed during the study are publicly available through the John Innes Centre Germplasm Resources Unit, with accession numbers provided in Table S11.

## Supporting information

**Fig. S1:** Waffle plots showing the frequency of *RHT1* haplotypes by ancestral group and population.

**Fig. S2:** Local and genome-wide genetic relationships of Watkins landraces and modern varieties carrying the *Rht-D1b* allele.

**Fig. S3:** Neighbour-joining phylogenetic tree constructed from SNPs in the 50 kb region surrounding *RHT-D1* after handling missing values by mean imputation.

**Fig. S4:** Plant height variation associated with the *Rht-D1* H92Y variant in parental lines and two F_2_ populations.

**Fig. S5:** GA sensitivity assays for *Rht-A1i*, *Rht-D1i* and *Rht-D1j* alleles in **(a)** leaf blade and **(b)** leaf sheath tissues.

**Fig. S6:** Phenotyping *Rht-A1i, Rht-D1i* and *Rht-D1j* alleles **(a)** Total stem length **(b-e)** Peduncle and subsequent internode lengths. **(f)** Harvest index.

**Fig. S7:** Phenotyping *Rht-A1i, Rht-D1i* and *Rht-D1j* alleles **(a)** Spike length **(b)** Spikelet number **(c)** Days to heading **(d)** Thousand grain weight (**e)** Hagberg falling number.

**Fig. S8:** Phenotyping *Rht-A1i, Rht-D1i* and *Rht-D1j* alleles **(a)** germination rate **(b)** Coleoptile length and **(c)** root length.

**Fig. S9:** Phenotyping *Rht-A1i, Rht-D1i* and *Rht-D1j* alleles for root length and area, with representative photos of root system architecture and root width profiles.

**Fig. S10:** Phenotype data of intragenic *RHT1* mutants in the Cadenza background.

**Fig. S11:** Effects of alternative *Rht1* alleles on grain development and phenology in 2024/2025 trial.

**Fig. S12:** Effects of alternative *Rht1* alleles on grain development and phenology in 2025/2026 trial.

**Table S1:** Primers used in this study.

**Table S2:** PACE assays used in this study.

**Table S3:** Mean and SE values for leaf blade and sheath lengths in GA sensitivity assays.

**Table S4:** Accession information for Watkins landraces and modern varieties, including *RHT1* haplotypes and mean height in three field environments.

**Table S5:** Frequency of *RHT1* haplotypes by ancestral group and population origin.

**Table S6:** Statistical analysis, estimated marginal means and standard error values of *RHT1* haplotype association with height.

**Table S7:** Plant height variation associated with the *Rht-D1* H92Y variant in parental lines and F_2_ segregants.

**Table S8:** Statistical analysis, estimated marginal means and standard error values of *Rht-A1i, Rht-D1i* and *Rht-D1j* alleles from field experiments.

**Table S9**: Statistical analysis, estimated marginal means and standard error values of *RHT1* alleles in seedling assays for coleoptile length, root length and germination rate.

**Table S10:** Statistical analysis, estimated marginal means and standard error values of *RHT1* alleles in seedling root assays using imaging.

**Table S11:** All intragenic *RHT-A1* and *RHT-D1* alleles.

**Table S12:** Statistical analysis, estimated marginal means and standard error values of *RHT-A1* and *RHT-D1* intragenic alleles in Cadenza.

**Table S13:** Statistical analysis, estimated marginal means and standard error values of *RHT-A1* and *RHT-D1* base edited lines in the glasshouse.

**Table S14:** Statistical analysis of *RHT-D1* intragenic alleles in Gleam, Paragon, Silverstone and Freiston in 2023/2024 field experiment.

**Table S15:** Statistical analysis of *RHT-D1* intragenic alleles in Gleam, Paragon, Silverstone and Freiston in 2024/2025 field experiment.

**Table S16:** Statistical analysis of *RHT-D1* intragenic alleles in Freiston and Silverstone in 2025/2026 field experiment.

