## Supplemental_figures for "Expanding the *RHT1* allelic series provides tailored dwarfing variation for wheat improvement"

**Fig. S1:** Waffle plots showing the frequency of *RHT1* haplotypes by ancestral group and population.

**Fig. S2:** Local and genome-wide genetic relationships of Watkins landraces and modern varieties carrying the *Rht-D1b* allele.

**Fig. S3:** Neighbour-joining phylogenetic tree constructed from SNPs in the 50 kb region surrounding *RHT-D1* after handling missing values by mean imputation.

**Fig. S4:** Plant height variation associated with the *Rht-D1* H92Y variant in parental lines and two $F_2$ populations.

**Fig. S5:** GA sensitivity assays for *Rht-A1i*, *Rht-D1i* and *Rht-D1j* alleles in **(a)** leaf blade and **(b)** leaf sheath tissues.

**Fig. S6:** Phenotyping *Rht-A1i, Rht-D1i* and *Rht-D1j* alleles **(a)** Total stem length **(b-e)** Peduncle and subsequent internode lengths. **(f)** Harvest index.

**Fig. S7:** Phenotyping *Rht-A1i, Rht-D1i* and *Rht-D1j* alleles **(a)** Spike length **(b)** Spikelet number **(c)** Days to heading **(d)** Thousand grain weight (**e)** Hagberg falling number.

**Fig. S8:** Phenotyping *Rht-A1i, Rht-D1i* and *Rht-D1j* alleles **(a)** germination rate **(b)** Coleoptile length and **(c)** root length.

**Fig. S9:** Phenotyping *Rht-A1i, Rht-D1i* and *Rht-D1j* alleles for root length and area, with representative photos of root system architecture and root width profiles.

**Fig. S10:** Phenotype data of intragenic *RHT1* mutants in the Cadenza background.

**Fig. S11:** Effects of alternative *Rht1* alleles on grain development and phenology in 2024/2025 trial.

**Fig. S12:** Effects of alternative *Rht1* alleles on grain development and phenology in 2025/2026 trial.

**Fig. S1:** Waffle plots showing the frequency of *RHT1* haplotypes by ancestral group and population.

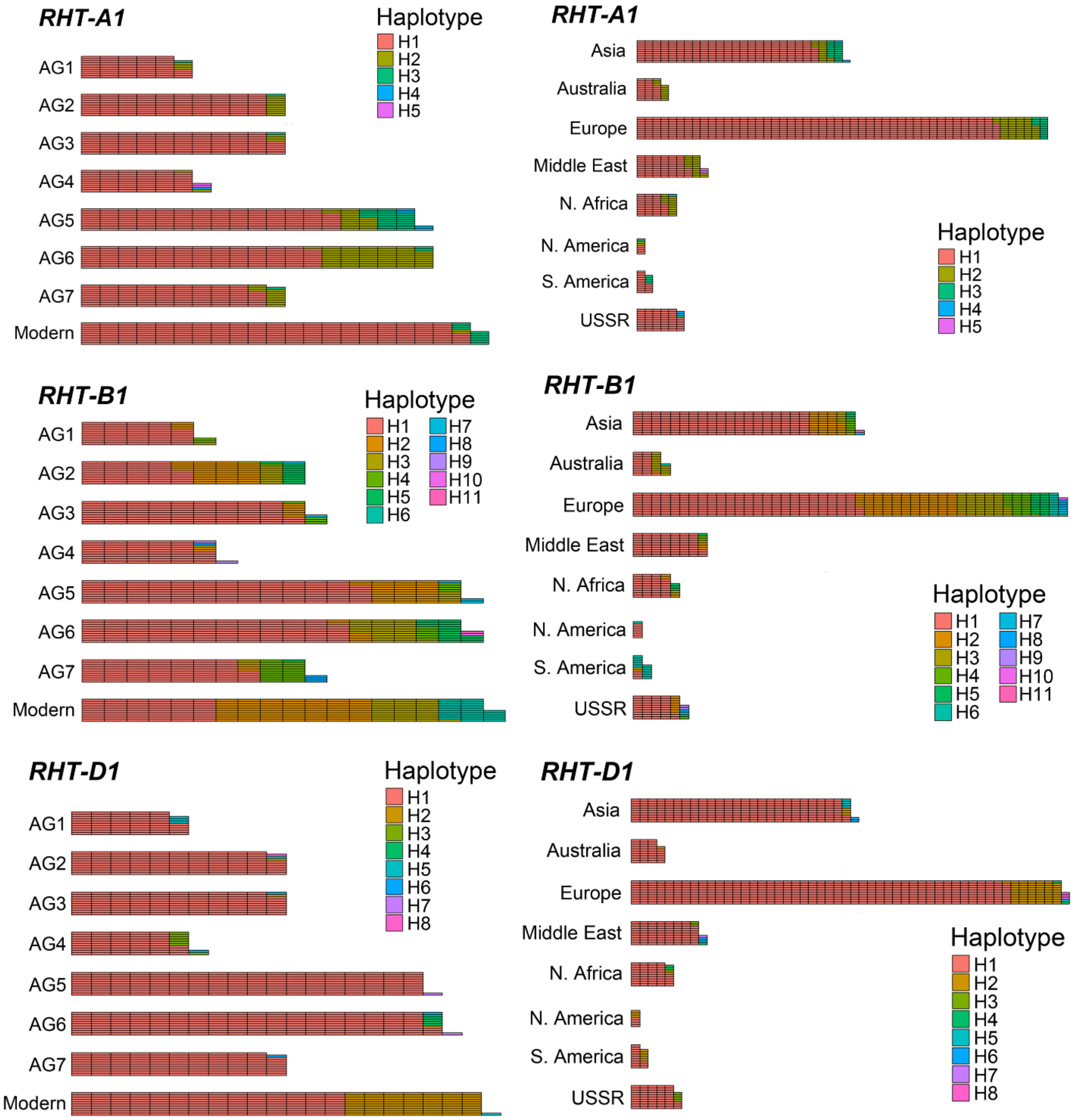

**Fig. S2:** Local and genome-wide genetic relationships of Watkins landraces carrying the *Rht-D1b* allele. (**a**) Genome-wide PCA based on SNPs across all chromosomes, coloured by ancestral group (AG1–AG7) with modern cultivars indicated separately. In contrast to the local analysis, the same three landraces cluster within the broader Watkins landrace diversity and do not group with modern cultivars, indicating that their overall genomic background remains characteristic of landraces. (**b**) Principal component analysis (PCA) based on SNPs within a 50 kb region flanking the *Rht-D1* locus. Watkins landraces are shown in grey, modern cultivars in blue, and landraces carrying the *Rht-D1b* allele (WATDE0413, WATDE0660 and WATDE0791) are highlighted in red. The *Rht-D1b*-carrying landraces cluster with modern cultivars and are positioned close to the Green Revolution donor line Norin 10, indicating shared local haplotypes at the *Rht-D1* region. (**c**) Neighbour-joining phylogenetic tree constructed from SNPs in the 50 kb region surrounding *Rht-D1* after excluding SNPs with missing values. Branches are coloured according to sample type (Watkins landraces, grey; modern cultivars, blue; *Rht-D1b* carriers, red). The highlighted sector shows that the *Rht-D1b*-carrying Watkins accessions cluster within a clade of modern cultivars including Norin 10, consistent with introgression of the semi-dwarf allele into otherwise landrace backgrounds.

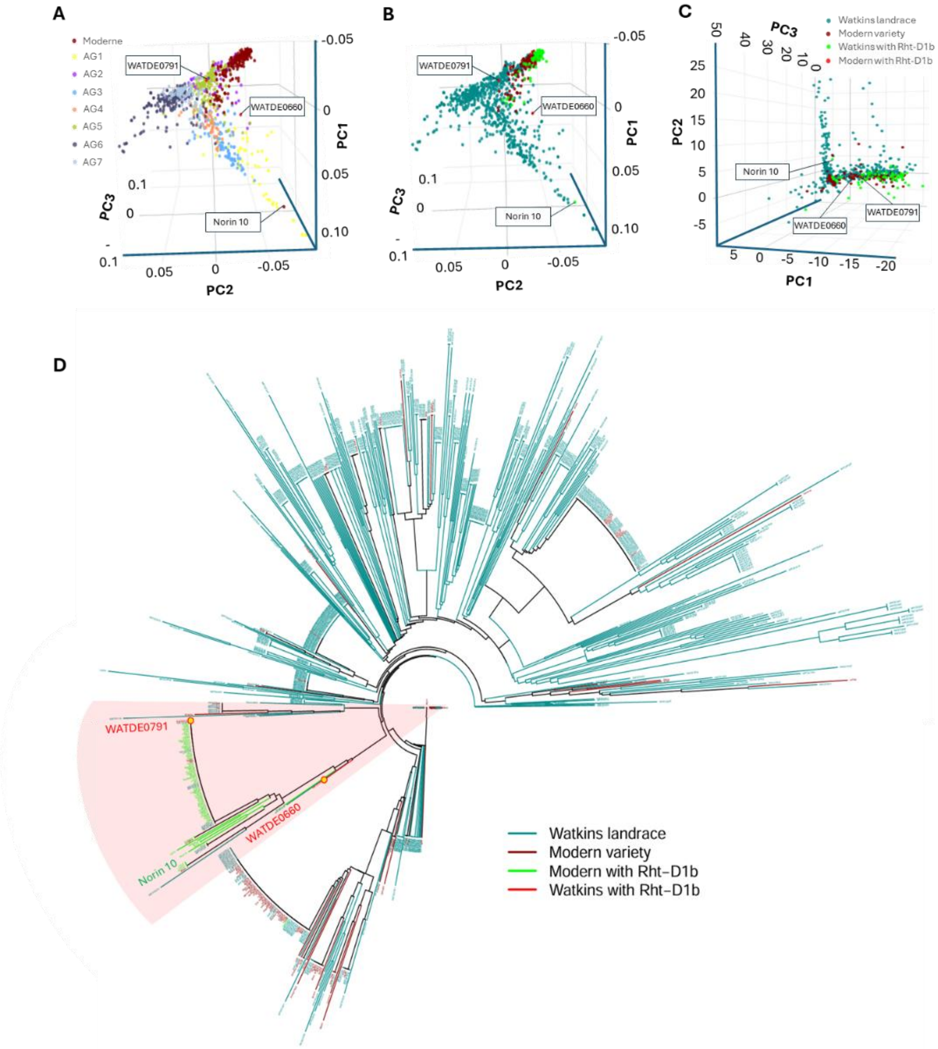

**Fig. S3:** Neighbour-joining analysis of the local *Rht-D1b* region following mean imputation of missing SNP data. Neighbour-joining trees were constructed using SNPs within 50 kb of *Rht-D1* based on **(a)** all SNPs in the region, **(b)** the 50 SNPs flanking the *Rht-D1b* allele, or **(C)** the 10 closest flaking SNPs. Branches are coloured according by sample category (landraces, grey; modern cultivars, blue; *Rht-D1b* carriers, red). In all analyses, the *Rht-D1b* Watkins accessions cluster with modern *Rht-D1b* cultivars, including Norin 10, consistent with introgression of the semi-dwarf allele into otherwise landrace genetic backgrounds.

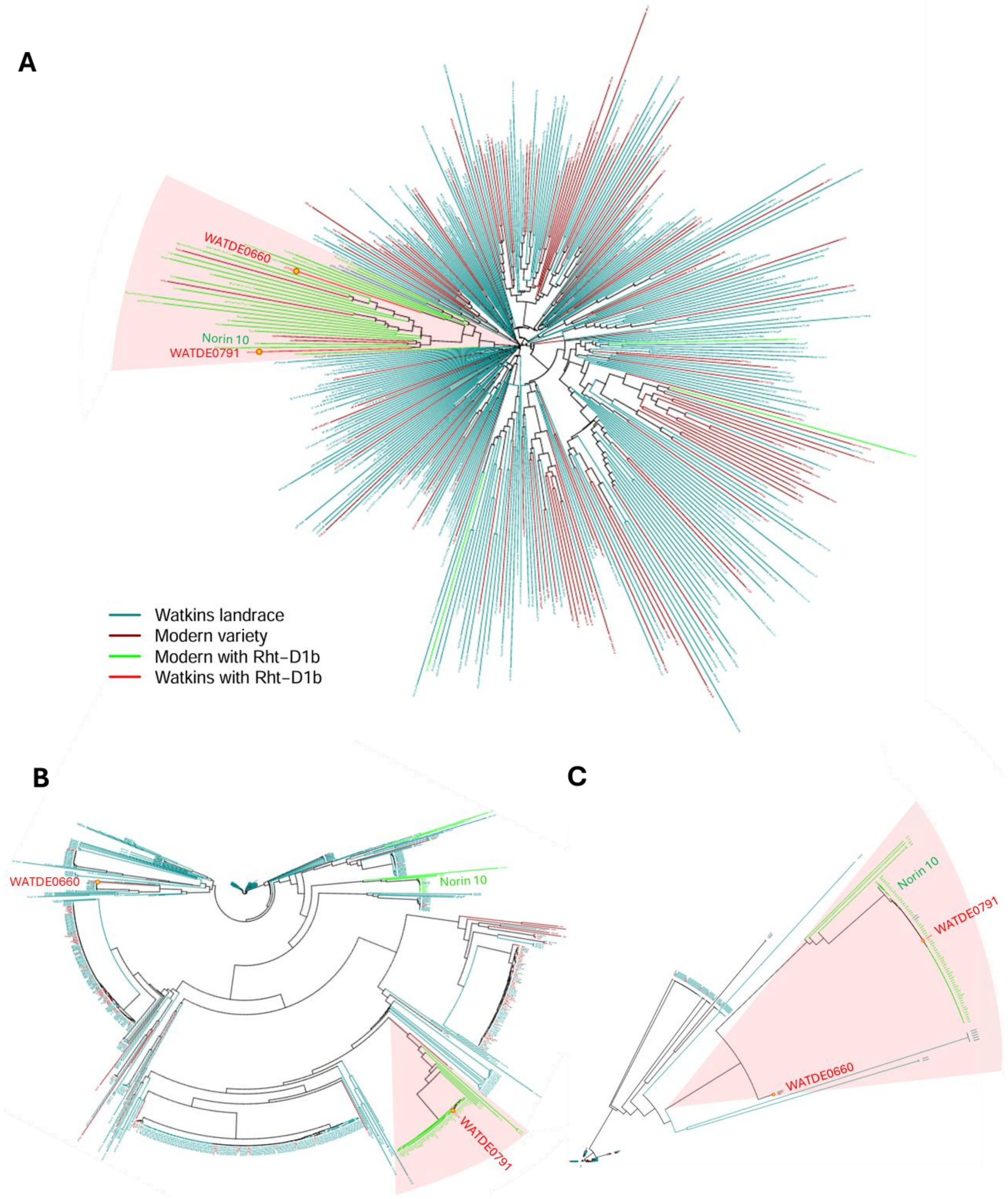

**Fig. S4:** Plant height variation associated with the *Rht-D1* H92Y variant in parental lines and two $F_2$ populations. Parental lines are Paragon and two landraces carrying the H92Y variant (WATDE0353 and WATDE0354). Homozygous $F_2$ segregants from crosses between each landrace and Paragon were selected, heterozygotes were excluded from the analysis. Horizontal black lines indicate means and error bars represent ± SD, with the number in each class indicated below each genotype.

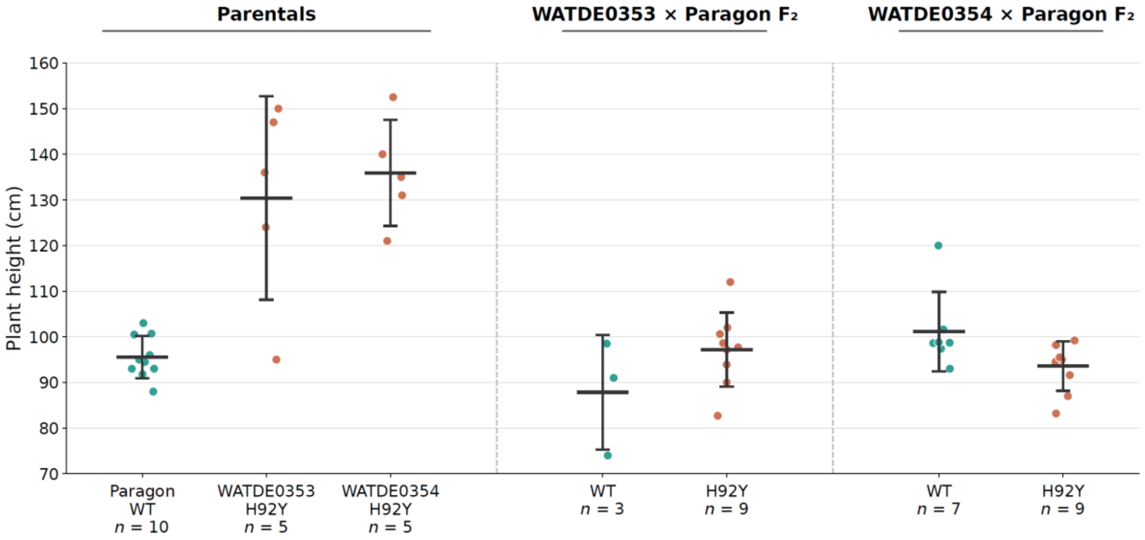

**Fig. S5:** GA sensitivity of seedlings carrying alternative *Rht1* alleles. Dose response analysis of **(a)** first leaf blade and **(b)** first leaf sheath from seedlings treated with 12 different concentrations of $GA_3$. Points show mean values ± SE ($n$ = 5-10). Lines show fitted dose-response curves.

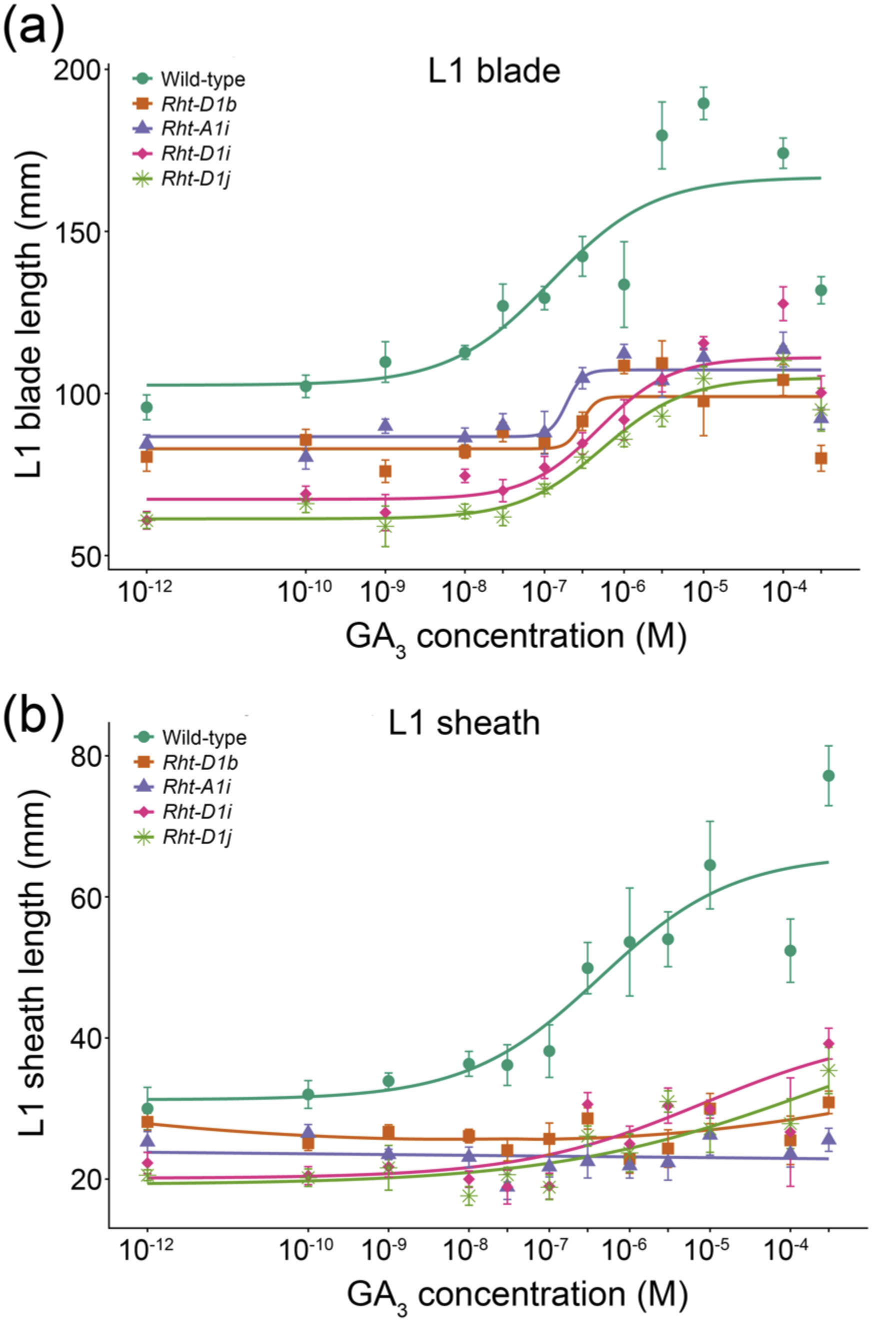

**Fig. S6:** Novel *RHT1* alleles differentially affect stem architecture and harvest index. **(a)** Total stem length, **(b)** peduncle length, **(c)** P-1 internode length, **(d)** P-2 internode length, **(e)** P-3 internode length and **(f)** harvest index of lines carrying novel *RHT1* alleles. Values represent emmeans ± SE from each field experiment. Bars indicate LSD at 5% significance level. All lines were in the Cadenza background.

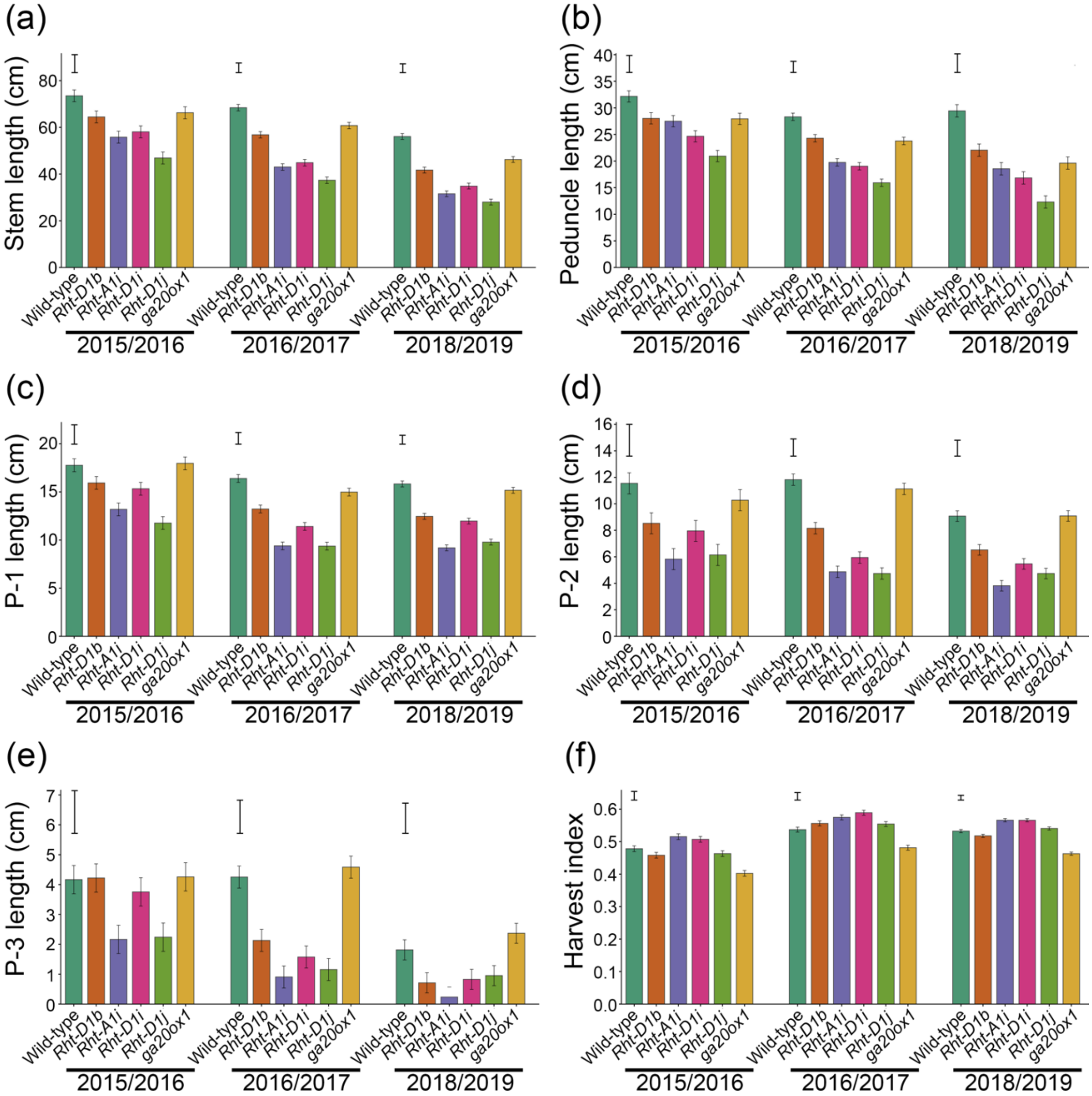

**Fig. S7**: Novel *RHT1* alleles differentially affect spike architecture, flowering time and grain quality traits. **(a)** Spike length, **(b)** spikelet number, **(c)** thousand grain weight (TGW) **(d)** Hagberg Falling Number and **(e)** Days to heading of lines carrying novel *RHT1* alleles. Values represent emmeans ± SE from each field experiment. Bars indicate LSD at 5% significance level. All lines were in the Cadenza background.

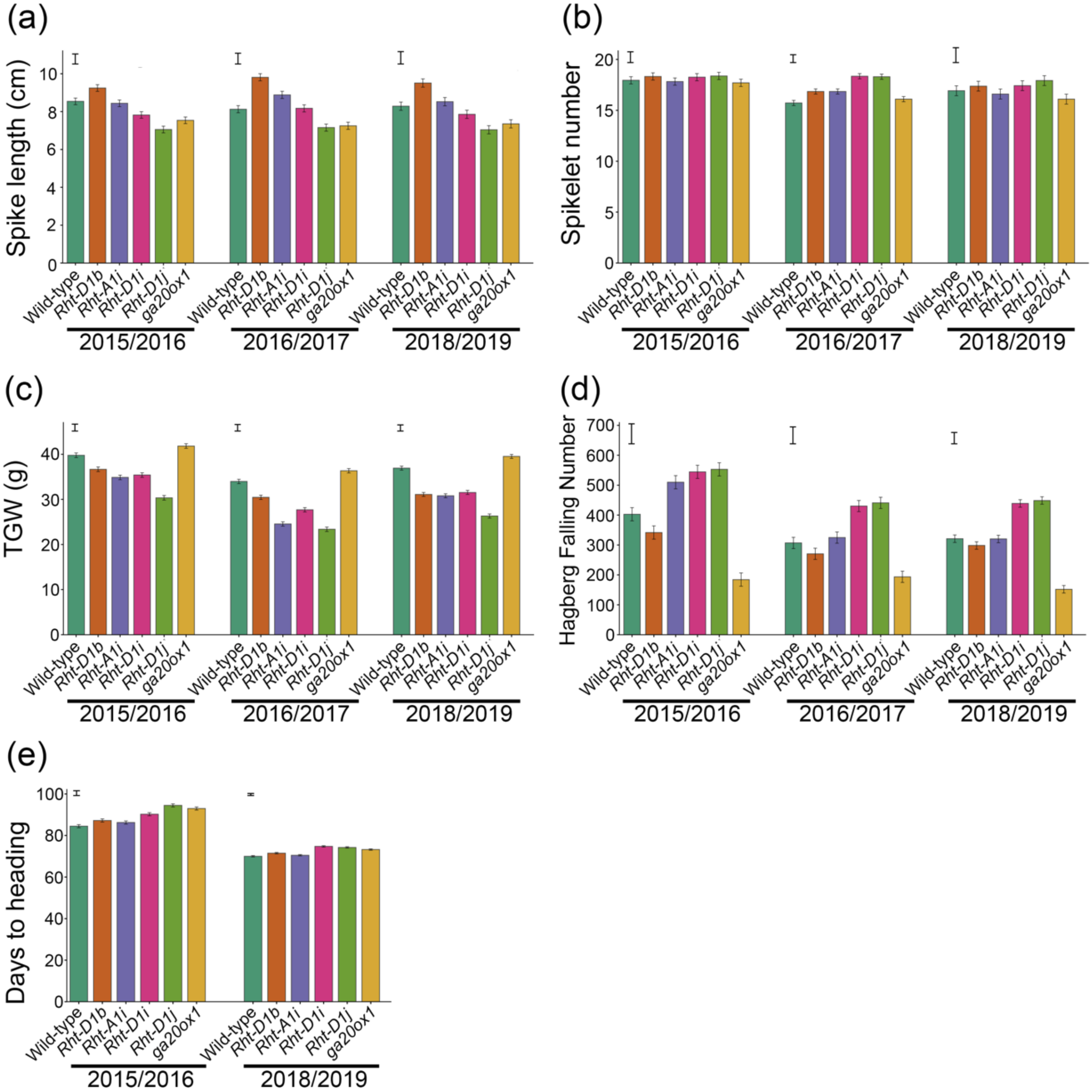

**Fig. S8:** Novel *RHT1* alleles differentially affect germination and seedling growth.
Seedling assays measuring **(a)** germination rate, **(b)** coleoptile length and **(c)** primary root length in lines carrying novel *RHT1* alleles. All lines were in the Cadenza background.

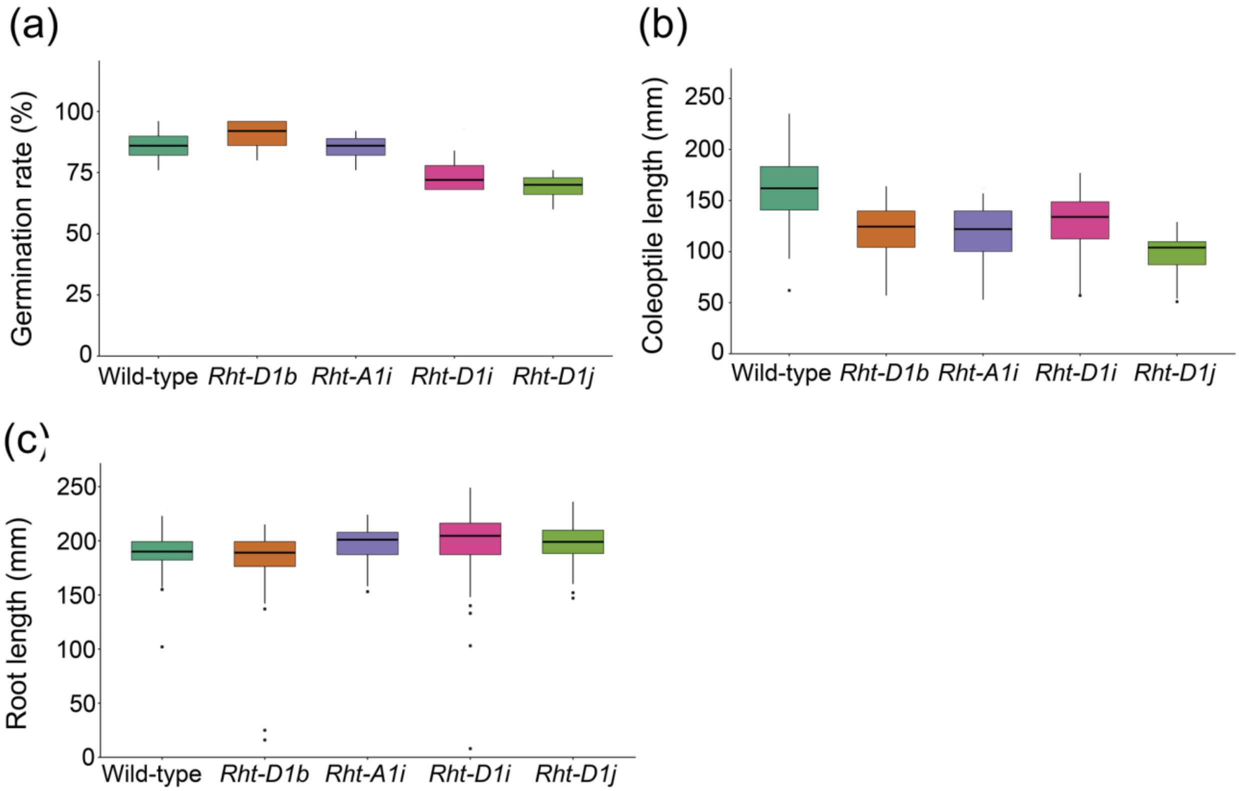

**Fig. S9**: Novel *RHT1* alleles differentially affect seedling root system architecture.
**(a)** total root length, **(b)** convex hull area. Boxplots show the median and interquartile range with points representing individual measurements and outliers. Different letters indicate significant differences between genotypes ($P < 0.05$). **(c)** Images of representative root structures of wild-type, *Rht-D1i* and *Rht-D1j.4* genotypes. Bar = 1 cm. **(d-e)** Maximum root structure width of wild-type, *Rht-D1i* and *Rht-D1j.4* genotypes plotted by distance from the seed.

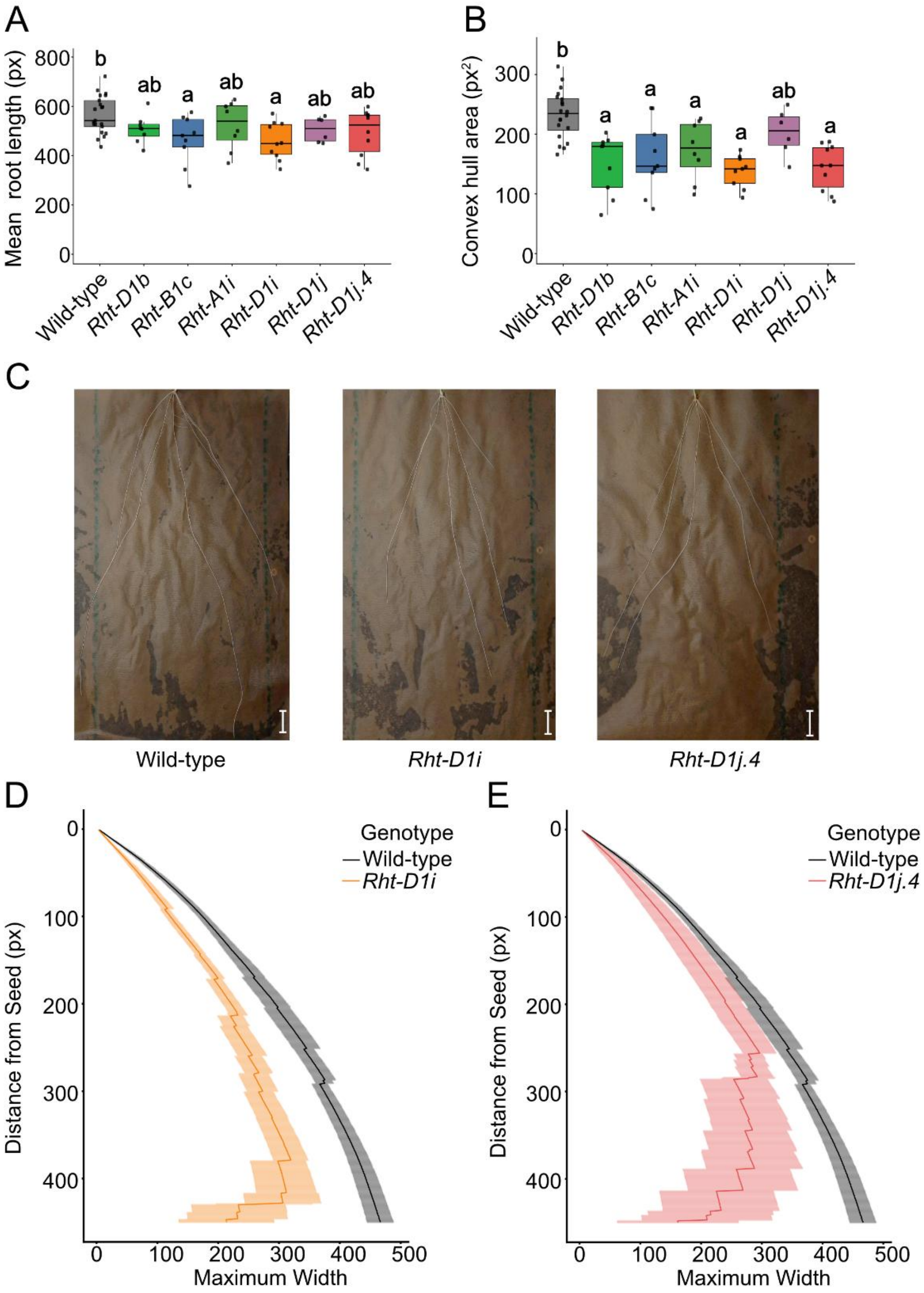

**Fig. S10:** Phenotype data of intragenic *RHT1* mutants in the Cadenza background. **(a)** Plot height **(b)** Days to heading, **(c)** TGW in 2020 **(d)** TGW in 2021, **(e)** Grains per spike **(f)** Spikelet number. Values are emmeans ± SE and bars indicate LSD at 5% significance level. Genotypes are ordered from shortest to tallest within each group.

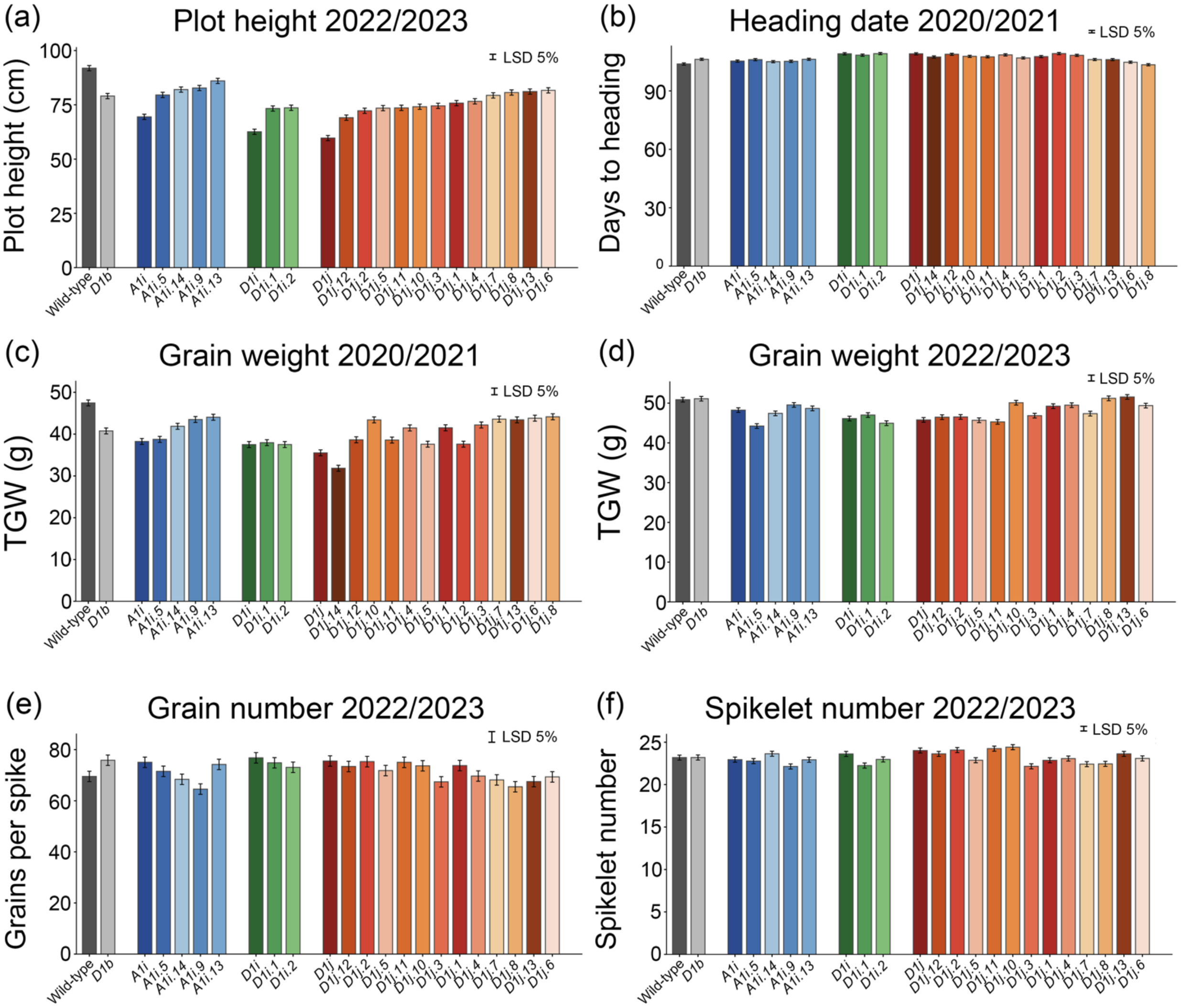

**Fig. S11:** Background-dependent effects of alterative *RHT1* alleles on plant height, grain yield and phenology in 2024/2025 trial. Effects of alternative *RHT-D1* alleles on **(a)** plant height, **(b)** Yield, **(c)** TGW, **(d)** grain number, **(e)** specific weight and **(f)** heading date across four wheat varieties in the 2024/2025 field trial. Values represent differences in emmeans relative to the parental allele in each background (*Rht-D1b* for Gleam, Silverstone and Freiston, *Rht-D1a* for Paragon), with error bars representing 95% confidence intervals (mean ± t × SED; t based on the denominator degrees of freedom). Alleles are ordered by increasing height effect in the Gleam background. Heading date measured as days to GS65.

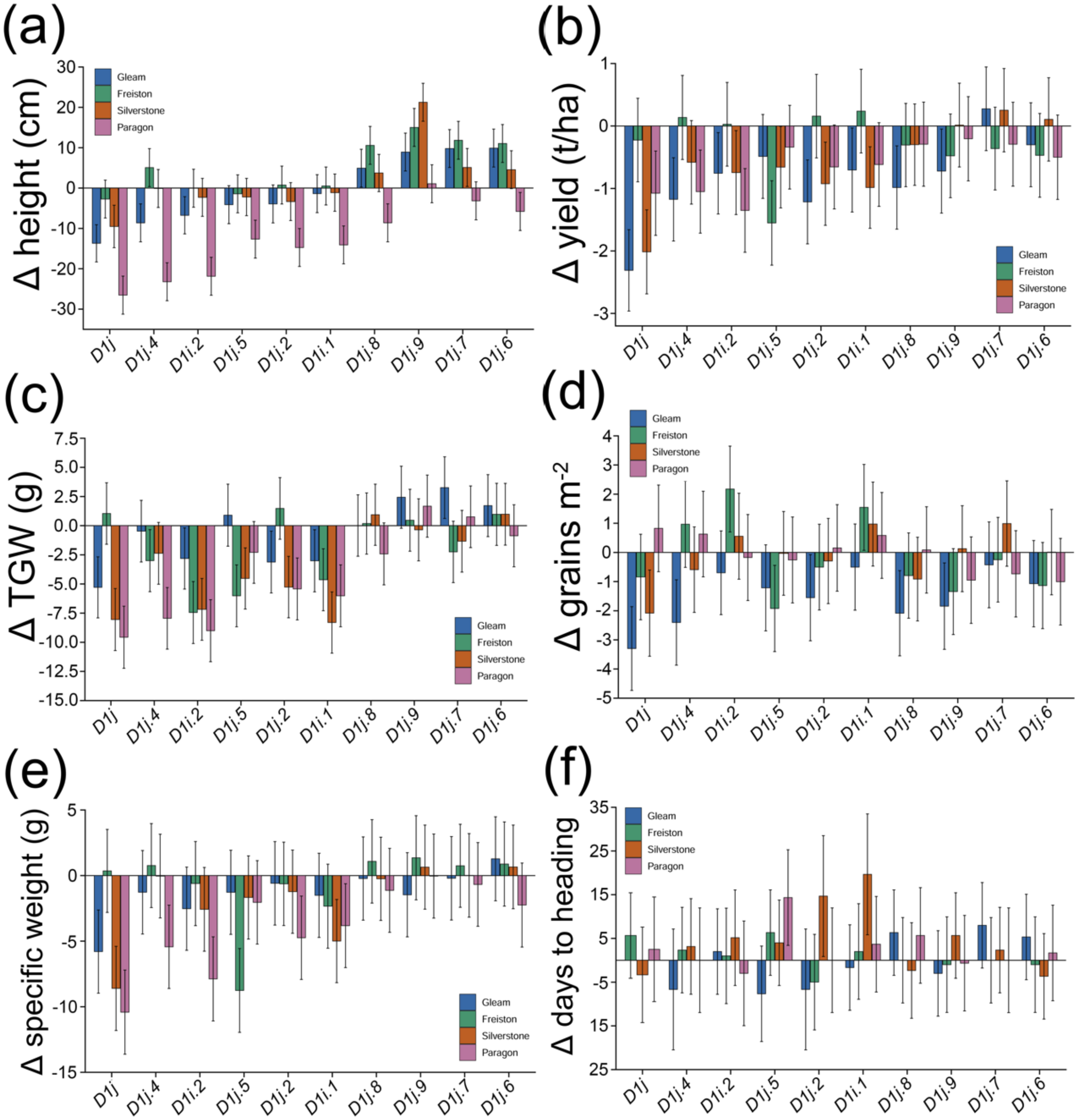

**Fig. S12:** Background-dependent effects of alterative *RHT1* alleles on plant height, grain yield and phenology in 2025/2026 trial. Effects of alternative *RHT-D1* alleles on **(a)** plant height, **(b)** Yield, **(c)** TGW, **(d)** grain number, **(e)** specific weight and **(f)** heading date across four wheat varieties in the 2025/2026 field trial. Values represent differences in emmeans relative to the parental *Rht-D1b* allele in Freiston and Silverstone backgrounds, with error bars representing 95% confidence intervals (mean ± t × SED; t based on the denominator degrees of freedom). Heading date measured as days to GS61.

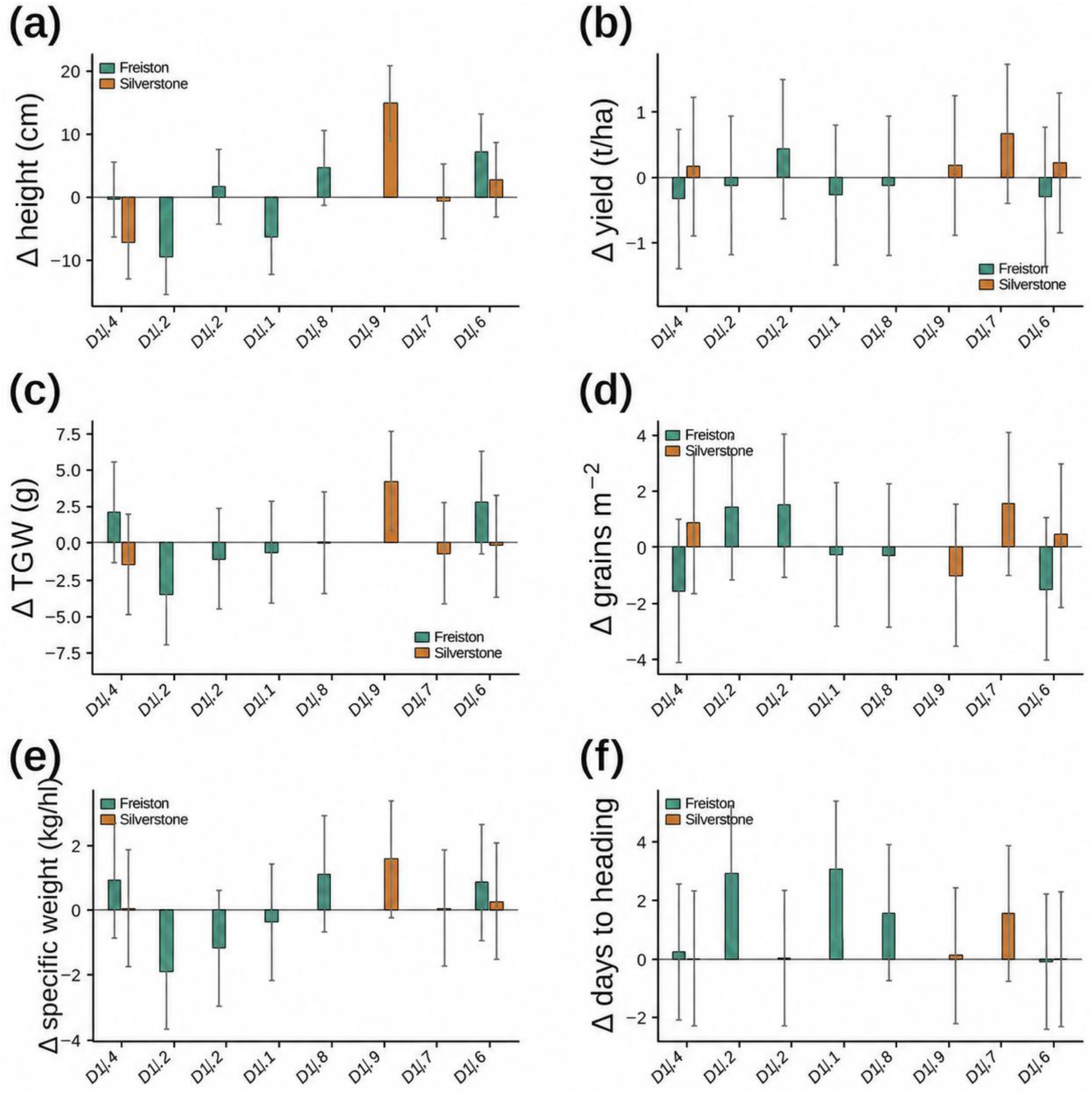
